# SEIPIN and CLSTN3B coordinate lipid droplet consolidation to enable brown adipocyte architectural plasticity

**DOI:** 10.64898/2026.12.13.773669

**Authors:** Chuanhai Zhang, Bufan Li, Mengchen Ye, Dengbao Yang, Meijuan Bai, Mei-Jung Lin, Xing Zeng

## Abstract

The ability to dynamically interconvert between monolocular and multilocular lipid droplet (LD) architectures is a defining feature of brown adipocytes. This plasticity presents two distinct biophysical challenges: overcoming the thermodynamic tendency of pre-existing dominant LDs to suppress nascent LD formation and subsequently directing the newly established LD population toward efficient consolidation. Here, using complementary genetic mouse and cellular models, we demonstrate that SEIPIN and CLSTN3B cooperate to regulate the timing and extent of LD population coarsening. SEIPIN is essential for the efficient establishment of a new population of small LDs from re-esterified fatty acids following stimulated lipolysis, thereby enabling multilocularity despite the presence of pre-existing large LDs. CLSTN3B promotes multipoint SEIPIN association with individual LDs in proportion to their surface area, whereas SEIPIN reciprocally stabilizes extensive CLSTN3B-mediated ER-LD interfaces. This cooperative junctional organization facilitates phospholipid trafficking and the acquisition of LD-associated proteins, thereby promoting LD expansion and maturation. Notably, the CLSTN3B-dependent enrichment of phosphatidylserine (PS) on LD surfaces favors CIDEA retention while restraining its accumulation at LD-LD junctions. Consequently, CLSTN3B deficiency results in premature CIDE-dependent LD fusion but inefficient subsequent assimilation, whereas CLSTN3B overexpression preserves small LDs while accelerating the emergence of dominant LDs. This early size polarization may provide the biophysical driving force for efficient eventual assimilation. Remarkably, CLSTN3B overexpression substantially restores lipid storage in SEIPIN-deficient adipocytes without restoring multilocularity. Together, our findings reveal how SEIPIN and CLSTN3B coordinately restrain the intrinsic thermodynamic and kinetic tendency of LDs to consolidate at distinct stages of population remodeling, enabling both the establishment of multilocularity and the efficient return toward monolocularity.

## Introduction

Brown adipose tissue (BAT) is a mammal-specific organ specialized in dissipating chemical energy as heat through non-shivering thermogenesis^1^. A defining morphological feature of brown adipocytes is their multilocular organization of lipid droplets (LDs), contrasting with the single large monolocular LD characteristic of white adipocytes. Classical histological and ultrastructural studies established that this organization is remarkably dynamic, with brown adipocytes exhibiting large lipid stores under conditions of low thermogenic demand and undergoing extensive LD remodeling upon cold exposure^2,3^. Such remodeling allows brown adipocytes to mobilize stored triglycerides (TGs) rapidly during thermogenic activation while retaining the capacity to replenish and consolidate lipid stores when energy expenditure subsides. While multilocularity is thought to facilitate rapid lipid mobilization during thermogenic activation by increasing the surface area accessible to lipolytic machinery, monolocularity may be equally advantageous for efficient lipid storage by minimizing the LD surface area relative to its volume. Thus, the ability to transition between these distinct architectures may be critical for adapting brown adipocyte function to changing metabolic demands, yet the molecular mechanisms governing this dynamic remodeling remain to be fully established.

LDs are organelles in which cells store neutral lipids, comprising a hydrophobic lipid core surrounded by a phospholipid monolayer and associated proteins that regulate lipid storage and mobilization. An intrinsic biophysical property of LD populations is their tendency to consolidate into fewer, larger droplets, a thermodynamically favorable process commonly referred to as coarsening^4–6^. A key mechanism underlying this process is Ostwald ripening, whereby neutral lipids are transferred from smaller to larger droplets, driven by differences in lipid chemical potential arising from droplet curvature and surface tension. Because LDs originate from and remain connected to the endoplasmic reticulum (ER), the hydrophobic inter-leaflet space of the ER membrane provides a medium through which TGs can redistribute between LDs. Previous work demonstrated that such ER-mediated Ostwald ripening contributes to the emergence of LD size heterogeneity and that the integral ER membrane protein SEIPIN counteracts the ripening-induced shrinkage of small LDs^7,8^. Thus, the establishment of a new LD population requires cellular mechanisms that overcome the thermodynamic advantage of pre-existing large LDs, a particularly profound challenge in brown adipocytes given their existing dominant LDs with dimensions far exceeding what is commonly encountered in non-adipocytes.

As the central mechanism to overcome this constraint, SEIPIN assembles into an oligomeric, cage-like complex that facilitates TG phase separation and the formation of nascent LDs^9–16^. Beyond initiating LD formation, SEIPIN also stabilizes ER-LD interfaces and facilitates the delivery of lipids and proteins to expanding LDs^7,17–19^. These complementary activities enable SEIPIN to promote the establishment and growth of nascent LDs despite their thermodynamic disadvantage relative to larger LDs. Interestingly, SEIPIN-deficient brown adipocytes exhibit enlarged LDs despite diminished tissue lipid stores, dysregulated lipolysis and impaired thermogenic adaptation^20–22^. These observations suggest that SEIPIN-dependent LD biogenesis may be particularly important for sustaining multilocularity in brown adipocytes, where large pre-existing LDs potentially impose a substantial constraint on the establishment of new LDs.

While ER-mediated Ostwald ripening presents a challenge to the establishment of a new LD population, cells have also evolved specialized machinery that facilitates lipid redistribution between existing LDs towards consolidation. In adipocytes, this process is prominently regulated by cell death-inducing DFFA-like effector (CIDE) family proteins. Pioneering studies demonstrated that CIDEC/FSP27 accumulates at LD-LD contact sites and facilitates directional lipid transfer from smaller to larger droplets^23^. This process represents a protein-facilitated form of Ostwald ripening that is topologically distinct from ER-mediated ripening, occurring directly across specialized interfaces between contacting LDs rather than through the intervening ER membrane^24–27^. Other studies established that CIDEA, which is highly enriched in murine brown adipocytes, similarly promotes LD assimilation and lipid storage^25,28–30^, whereas CIDEA/C deficiency leads to the accumulation of smaller LDs and altered energy metabolism^28,29,31^. Intriguingly, CIDEA is particularly abundant in multilocular brown adipocytes, whereas its abundance declines under conditions favoring LD enlargement and consolidation^32,33^. This seemingly paradoxical relationship suggests that the recruitment of CIDEA to LD surfaces and the engagement of its lipid-transfer activity are subject to distinct regulatory mechanisms. Indeed, CIDEA/C activity is regulated by mutual inhibition or interactions with other LD surface molecules, including PLIN1 and anionic phospholipids^30,34–37^. How the LD surface environment regulates CIDE activity to shape LD population architecture in brown adipocytes remains unclear.

Recent studies identified Calsyntenin 3β (CLSTN3B) as an adipocyte-enriched protein that localizes to ER-LD contact sites through an N-terminal LD-targeting region and a C-terminal ER transmembrane domain^38,39^. We previously demonstrated that CLSTN3B employs an arginine-rich segment to promote extensive ER-LD contacts and hemifusion-like membrane bridges, facilitating ER-to-LD phospholipid transfer required for LD expansion and maturation. Loss of CLSTN3B reduces LD surface phospholipid coverage and the abundance of LD-associated proteins, including PLIN1, CIDEA, and CIDEC. These structural deficiencies are accompanied by functional impairment: elevated basal lipolysis, attenuated responsiveness to norepinephrine stimulation, and impaired lipid storage capacity. Conversely, CLSTN3B overexpression enhances LD expansion and lipid storage, particularly in white adipocytes^39^. These findings suggest that CLSTN3B supports the functional specialization of LDs, allowing secure lipid storage under basal conditions while preserving their capacity for rapid mobilization upon adrenergic stimulation. In a separate study, Qian et al. reported that CLSTN3B promotes brown adipocyte multilocularity by interacting with CIDE proteins and restricting their LD fusion activity, thereby facilitating lipid utilization^38^. Although this mechanism provides a plausible explanation for the maintenance of small LDs in thermogenic adipocytes, the apparent restriction of LD enlargement contrasts with our observed ability of CLSTN3B to promote LD expansion and lipid storage in white adipocytes. These observations raise a broader question of whether CLSTN3B primarily acts to enforce multilocularity or instead participates in a dynamic LD maturation program that supports both multilocular and monolocular architectures according to metabolic demand.

Here, using complementary genetic mouse and cellular models, we identify a molecular partnership between SEIPIN and CLSTN3B that enables brown adipocytes to dynamically regulate the intrinsic tendency of LDs to consolidate. SEIPIN supports the establishment of a new LD population during stimulated lipolysis, allowing brown adipocytes to overcome the thermodynamic dominance of pre-existing large LDs. Beyond LD biogenesis, SEIPIN and CLSTN3B cooperate to establish an adaptable network of ER-LD junctions that scales with LD surface expansion and facilitates phospholipid and protein delivery and surface maturation. We further identify the anionic phosphatidylserine (PS) as a key regulator of CIDEA activity that links LD surface maturation to the timing of LD assimilation. By restraining premature CIDE-dependent assimilation while supporting selective LD expansion, CLSTN3B promotes the establishment of LD size polarization, which may in turn facilitate the subsequent consolidation of lipid stores into dominant LDs. Together, our findings reveal how the coordinated restraint of two topologically distinct routes of lipid redistribution enables both the establishment of multilocularity and the efficient return toward monolocularity in response to changing metabolic demands.

## Results

### CLSTN3B promotes monolocularity under lipid-storage conditions

We previously observed increased sympathetic innervation and smaller LDs in BAT of CLSTN3B transgenic (*Clstn3b* Tg) mice^40^, raising the possibility that enhanced sympathetic activity contributes to their pronounced multilocular phenotype. However, another study proposed that CLSTN3B acts cell-autonomously to inhibit CIDEA-mediated LD fusion, thereby enforcing multilocularity in brown adipocytes^38^. This model predicts that *Clstn3b* Tg adipocytes should retain smaller, more numerous LDs than WT adipocytes even when sympathetic stimulation is diminished. To test this prediction, we examined BAT morphology following thermoneutral acclimation or sympathetic denervation, a more thorough setting. Successful denervation was confirmed by high-performance liquid chromatography coupled to electrochemical detection (HPLC-ECD), which revealed nearly complete depletion of tissue norepinephrine (NE), and by dramatically reduced tubulin β3 immunostaining (Fig. S1A-C).

Contrary to this prediction, *Clstn3b* Tg BAT exhibited a more pronounced shift toward monolocular morphology under both conditions (Fig. 1A-L). Following thermoneutral acclimation, *Clstn3b* Tg BAT displayed significantly reduced LD number density and increased 90th percentile LD diameter, whereas the increase in median diameter was more modest (Fig. 1A-D). Area-weighted LD-size distributions revealed a marked enrichment of lipid area within larger droplets in *Clstn3b* Tg BAT (Fig. 1E). Notably, noncumulative number-weighted frequency distributions demonstrated that this enlargement was not uniform across the LD population. Instead, *Clstn3b* Tg BAT exhibited a selective reduction in the relative abundance of intermediate-sized LDs, accompanied by enrichment of larger LDs, while the smallest LD population remained relatively preserved (Fig. 1F). Sympathetic denervation further accentuated this phenotype, producing significant increases in both median and 90th percentile LD diameters, reduced LD number density, and a pronounced redistribution of LD area toward larger droplets (Fig. 1G-L). These findings demonstrate that CLSTN3B promotes LD enlargement and consolidation when sympathetic drive is diminished, rather than intrinsically enforcing multilocularity.

**Figure 1.**
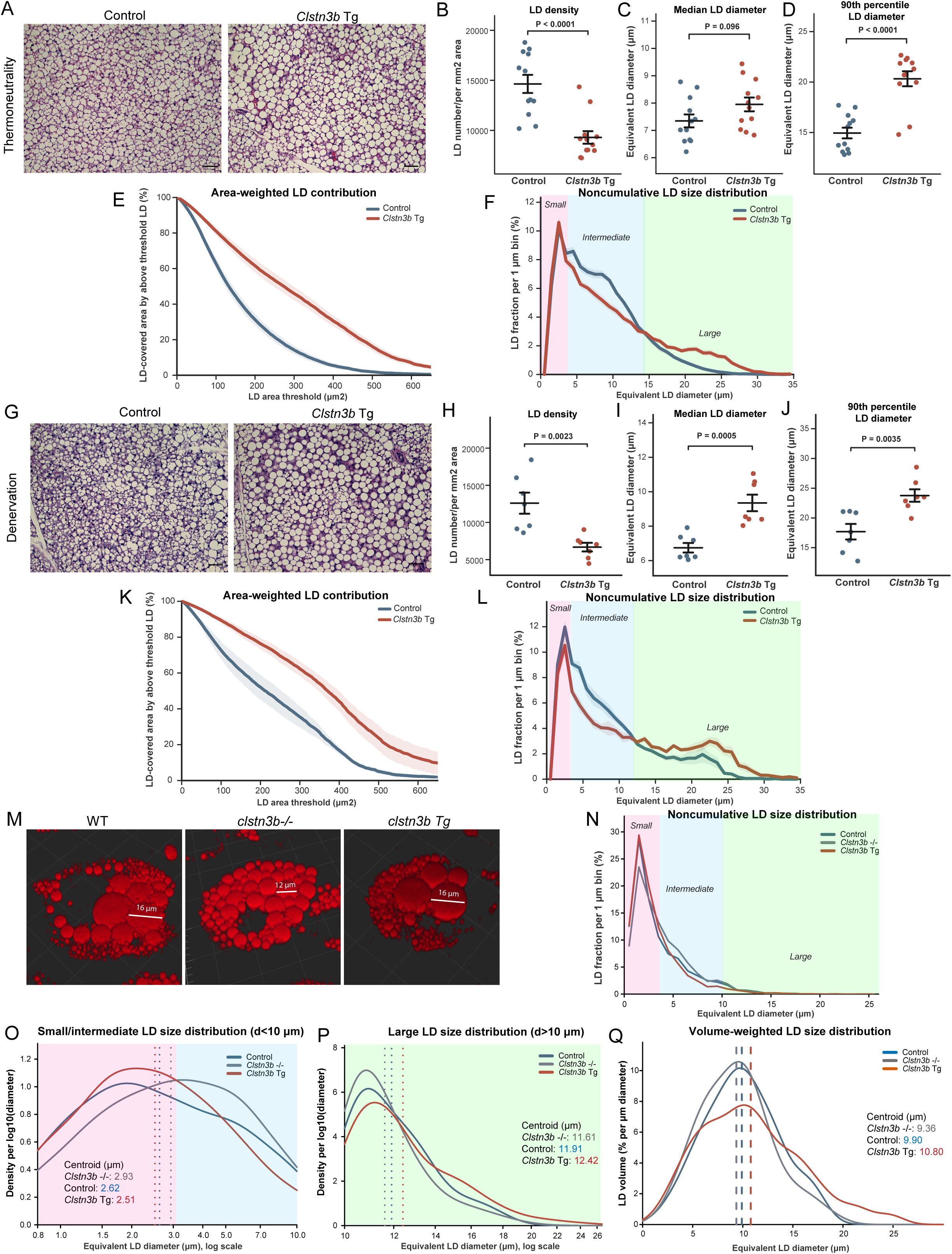
CLSTN3B promotes lipid droplet enlargement and size polarization under reduced sympathetic drive. a-f, Analysis of BAT morphology following thermoneutral acclimation. **a,** Representative H&E-stained sections of BAT from control and *Clstn3b* Tg mice. Scale bar: 100 μm. **b-d,** LD number per unit LD-covered area (b), median LD diameter (c) and 90th percentile LD diameter (d). **e,** Area-weighted complementary cumulative distribution showing the percentage of total LD-covered area contributed by LDs exceeding the indicated area threshold. **f,** Noncumulative LD diameter frequency distributions. **g-l,** Corresponding analyses of BAT following sympathetic denervation, presented as in a-f. Scale bar: 100 μm. **m-q,** Analysis of LD size distributions in stromal vascular fraction (SVF)-derived brown adipocytes from WT, *Clstn3b*⁻/⁻ and *Clstn3b* Tg mice. **m,** Representative three-dimensional reconstructions of LDs. **n,** Noncumulative LD diameter frequency distributions. **o,p,** Smoothed density distributions of LD diameters on a logarithmic scale for small and intermediate-sized LDs (diameter <10 µm; o) and large LDs (diameter >10 µm; p). Dotted lines indicate the centroids of the respective distributions. **q,** Volume-weighted LD diameter distributions showing the partitioning of total LD volume among differently sized LDs. Dashed lines indicate volume-weighted distribution centroids. LD diameters were calculated as equivalent circular diameters for histological sections and equivalent spherical diameters for three-dimensional reconstructions of SVF-derived adipocytes. Shaded bands surrounding distribution curves indicate variability across histological images, whereas shaded background regions denote the indicated LD size ranges. In b-d and h-j, each dot represents an individual histological field. Multiple representative fields were acquired from five mice per genotype to capture intra-animal morphological heterogeneity and inter-animal biological variability (n = 12 fields per genotype for thermoneutral acclimation and n= 7 fields per genotype for denervation). Data are mean ± s.e.m. Exact P values are indicated.

To investigate the adipocyte-intrinsic function of CLSTN3B independently of sympathetic input in an alternative setting, we examined LD morphology in brown adipocytes differentiated from stromal vascular fraction (SVF) cells of WT, *Clstn3b* knockout (KO), and *Clstn3b* Tg mice. Three-dimensional LD reconstructions of WT adipocytes revealed a strikingly heterogeneous distribution of LD sizes, with numerous small LDs coexisting with a population of intermediate-sized LDs and a few exceptionally large ones (Fig. 1M). This size heterogeneity appeared substantially diminished in *Clstn3b* KO adipocytes, which were predominantly populated by intermediate-sized LDs. Conversely, in *Clstn3b* Tg adipocytes, the polarity of the LD size distribution became accentuated, with an increased prominence of both small and exceptionally large LDs at the expense of intermediate-sized LDs.

To quantitatively assess these morphological differences, we generated noncumulative number-weighted LD size distribution curves (Fig. 1N), which confirmed a reduced representation of small LDs and an increased representation of intermediate-sized LDs in *Clstn3b* KO adipocytes, with the opposite trend in *Clstn3b* Tg adipocytes. However, unlike the LD size distributions derived from BAT histological sections (Fig. 1F, L), the population of large LDs was less readily discernible in these distribution curves, possibly reflecting the more limited lipid accumulation in SVF-derived adipocytes differentiated *in vitro*. We therefore examined the size distributions of small/intermediate and large LD populations separately. Within the 0.8-10 µm diameter range, *Clstn3b* KO adipocytes displayed a rightward shift in the LD size density distribution, with a centroid of 2.93 µm compared with 2.62 µm in WT and 2.51 µm in *Clstn3b* Tg adipocytes (Fig. 1O). Conversely, among LDs exceeding 10 µm in diameter, *Clstn3b* Tg adipocytes displayed the largest centroid (12.42 µm), compared with 11.91 µm in WT and 11.61 µm in KO adipocytes (Fig. 1P).

Despite the greater representation of small LDs in *Clstn3b* Tg adipocytes, volume-weighted instead of number-weighted LD size distributions revealed a preferential partitioning of stored lipid into larger LDs, with a centroid of 10.80 µm compared with 9.90 µm in WT and 9.36 µm in *Clstn3b* KO adipocytes (Fig. 1Q). Thus, CLSTN3B deficiency preferentially favors the accumulation of intermediate-sized LDs, whereas CLSTN3B overexpression accentuates the polarity of the LD size distribution while promoting lipid storage in a small population of dominant LDs. These findings in cultured brown adipocytes are consistent with our *in vivo* observations under conditions of diminished or ablated sympathetic drive, supporting an adipocyte-intrinsic role of CLSTN3B in shaping LD architecture.

Together, these findings establish that CLSTN3B regulates LD-size polarization rather than simply maintaining multilocularity. Its ability to support the coexistence of numerous small LDs and a limited population of exceptionally large droplets suggests distinct roles in small LD stabilization and selective enlargement. When sympathetic activity is present, CLSTN3B-dependent regulation of BAT innervation and stabilization of small LDs may favor a multilocular architecture. Conversely, under conditions of diminished sympathetic stimulation and enhanced lipid storage, its adipocyte-intrinsic activity favors LD consolidation. This context-dependent behavior provides a framework for reconciling the apparently opposing effects of CLSTN3B on LD morphology and suggests that CLSTN3B coordinates LD architecture with the metabolic state of brown adipocytes.

### CLSTN3B interacts with SEIPIN and promotes the establishment of multiple SEIPIN-associated ER-LD junctions

To understand how CLSTN3B promotes LD size polarization and supports the expansion of dominant LDs, we sought to identify interacting proteins that may cooperate with CLSTN3B at ER-LD junctions. We integrated three complementary proteomic datasets: our previously published LD proteomics from WT and *Clstn3b* knockout (KO) BAT^39^, endogenous CLSTN3B immunoprecipitation followed by mass spectrometry (IP-MS) from WT and *Clstn3b* KO BAT, and FLAG affinity purification-mass spectrometry of CLSTN3B expressed in HEK293F cells. Strikingly, SEIPIN (encoded by *Bscl2*), a central regulator of LD biogenesis, emerged as a prominent candidate across all three analyses: SEIPIN exhibited the greatest reduction in LD association in *Clstn3b* KO BAT, was the most strongly enriched protein in endogenous CLSTN3B immunoprecipitates (Fig. 2A-B, Table S1), and was selectively recovered with FLAG-tagged CLSTN3B expressed in HEK293F cells (Table S2). The convergence of these independent approaches suggested a functional association between CLSTN3B and SEIPIN, two proteins implicated in distinct aspects of LD formation.

**Figure 2.**
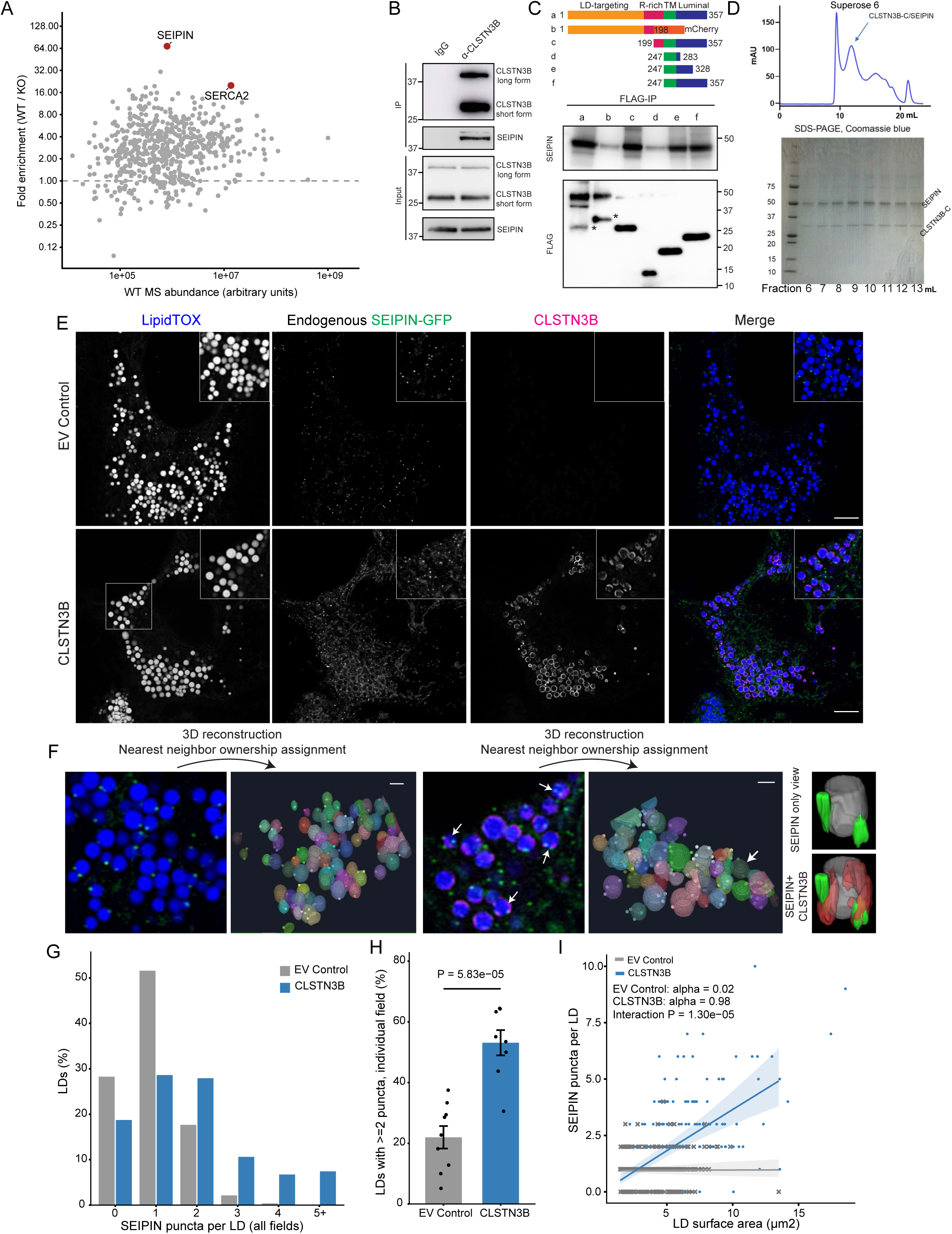
CLSTN3B interacts with SEIPIN and promotes the establishment of multiple SEIPIN-associated ER-LD junctions. a, Mass spectrometric analysis of endogenous CLSTN3B immunoprecipitates from brown adipose tissue (BAT) of WT and *Clstn3b* KO mice. Protein enrichment in WT relative to KO immunoprecipitates is plotted against protein abundance in WT immunoprecipitates. SEIPIN and SERCA2A are highlighted. **b,** Co-immunoprecipitation of endogenous CLSTN3B and SEIPIN from BAT microsomal extracts. Non-specific IgG was used as a negative control. **c,** Schematic of CLSTN3B truncation constructs and immunoblot analysis of SEIPIN co-immunoprecipitated with the indicated FLAG-tagged CLSTN3B constructs. The LD-targeting domain, arginine-rich region, ER transmembrane domain (TM) and ER luminal domain are indicated. Numbers denote amino acid positions. **d,** Size-exclusion chromatography profile of the co-purified CLSTN3B C-terminal fragment (CLSTN3B-C) and SEIPIN complex on a Superose 6 column. Coomassie blue staining of SDS–PAGE-resolved proteins from the indicated elution fractions is shown below. **e,** Representative fluorescence microscopy images of cells expressing endogenously GFP-tagged SEIPIN (green) transfected with empty vector (EV) or CLSTN3B (magenta). LDs were stained with LipidTOX (blue). Insets show magnified views of the indicated regions. Scale bars, 5 µm. **f,** Magnified fluorescence images and corresponding three-dimensional reconstructions of individual LDs and associated SEIPIN puncta from EV control and CLSTN3B-expressing cells. SEIPIN puncta were assigned to individual LDs based on nearest-neighbour surface proximity, with each LD and its associated SEIPIN puncta displayed in the same pseudocolour. Arrows indicate representative LDs associated with multiple SEIPIN puncta. Three-dimensional views of this specific individual LD showing SEIPIN alone or together with CLSTN3B are shown on the right. Scale bars, 1 µm. **g,** Frequency distribution of the number of SEIPIN puncta associated with individual LDs, pooled across all imaged fields. **h,** Percentage of LDs associated with two or more SEIPIN puncta in individual fields. Each dot represents one imaging field (n = 9 and 8 fields for EV control and CLSTN3B, respectively). Data are mean ± s.e.m. Statistical significance was determined using a two-sided Welch’s t-test. **i,** Scaling relationship between the number of LD-associated SEIPIN puncta and LD surface area. Each dot represents an individual LD. Solid lines represent fitted power-law relationships estimated using Poisson regression, with shaded regions indicating confidence intervals. The scaling exponent (α) describes the dependence of SEIPIN puncta number on LD surface area, with α = 0 indicating size-independent association and α = 1 indicating proportional scaling with surface area. Statistical significance of the interaction between CLSTN3B expression and LD surface area was assessed using field-clustered standard errors. Exact P values are indicated.

We next characterized the molecular basis of this association. Domain-mapping experiments revealed that SEIPIN associates with the C-terminal ER-localized region of CLSTN3B, but not its N-terminal LD-targeting region. Truncation analysis indicated that the luminal sequence of CLSTN3B contributes to SEIPIN association (Fig. 2C). Replacement of the ER luminal sequence of CLSTN3B with the corresponding sequence from its homolog CLSTN1 (C1 hybrid mutant) also markedly reduced SEIPIN binding, further supporting the importance of the luminal sequence in mediating this interaction (Fig. S2). When the C-terminal fragment of CLSTN3B (CLSTN3B-C) and SEIPIN were co-expressed in HEK293F suspension cells, the two proteins co-purified through tandem affinity purification and co-eluted over a broad range of molecular sizes on a Superose 6 size-exclusion column, with approximately stoichiometric recovery (Fig. 2D).

Having established that CLSTN3B physically interacts with SEIPIN through its ER luminal domain, we next sought to determine how this interaction influences the spatial organization of SEIPIN at ER-LD interfaces. To circumvent potential artifacts associated with SEIPIN overexpression, we took advantage of a previously described cell line in which endogenous SEIPIN is GFP-tagged^12^. In empty vector (EV) control cells, SEIPIN predominantly appeared as discrete puncta, whereas expression of CLSTN3B markedly increased the prevalence of SEIPIN puncta distributed along individual LD surfaces (Fig. 2E). To resolve the association of individual SEIPIN puncta with LDs, we developed a three-dimensional segmentation and nearest-neighbor ownership assignment algorithm that identifies individual LDs and assigns SEIPIN puncta to their respective LDs. Consistent with a previous report^19^, LDs in control cells were most frequently associated with a single SEIPIN punctum (Fig. 2F). In contrast, LDs associated with multiple SEIPIN puncta were readily observed in CLSTN3B-expressing cells (Fig. 2F). Three-dimensional reconstruction further revealed extensive spatial overlap between CLSTN3B and LD-associated SEIPIN signals, consistent with their physical interaction (Fig. 2F). Quantification of the distribution of SEIPIN puncta number per LD revealed a pronounced shift toward multipoint SEIPIN association upon CLSTN3B expression (Fig. 2G). Notably, the proportion of LDs associated with three or more SEIPIN puncta across all imaging fields increased approximately tenfold, and LDs associated with five or more puncta were observed exclusively in CLSTN3B-expressing cells (Fig. 2G). Analysis at the level of individual imaging field confirmed a robust increase in the proportion of LDs associated with at least two SEIPIN puncta (Fig. 2H).

These observations raised the question of whether CLSTN3B may alter how SEIPIN association scales with LD size. To quantitatively assess this idea, we examined the relationship between SEIPIN puncta number and LD surface area. Remarkably, whereas SEIPIN puncta number exhibited little dependence on LD surface area in the control population, it increased nearly proportionally with LD surface area in CLSTN3B-expressing cells, yielding scaling exponents of 0.02 and 0.98, respectively (P = 1.30 × 10^-5^ for the interaction; Fig. 2I). Thus, rather than uniformly enhancing SEIPIN association with LDs, CLSTN3B enables the establishment of multiple SEIPIN-associated ER-LD junctions in a manner that scales with LD surface expansion. These findings suggest that CLSTN3B confers upon the SEIPIN machinery the capacity to accommodate the increasing demands of LD growth, while also providing a mechanistic explanation for the pronounced depletion of SEIPIN in the LD proteome of *Clstn3b* KO brown adipocytes^39^: in the absence of CLSTN3B, SEIPIN association fails to scale with LD growth, potentially limiting the number of SEIPIN assemblies retained at the ER-LD interface of mature LDs.

### Reciprocal regulation of ER-LD junctional organization by SEIPIN and CLSTN3B promotes LD maturation

Having established the physical association between CLSTN3B and SEIPIN and the ability of CLSTN3B to promote the formation of multiple SEIPIN-containing ER-LD contact sites, we next investigated whether SEIPIN reciprocally facilitates the extensive association of CLSTN3B with LD surfaces. To this end, we expressed CLSTN3B in a previously established SEIPIN-deficient SUM159 cell line and its parental WT control^17^. Whereas CLSTN3B extensively decorated LD surfaces in WT cells, its association with individual LDs was markedly restricted and discontinuous in SEIPIN-deficient cells (Fig. 3A). Quantitative analysis of CLSTN3B surface coverage based on three-dimensional reconstruction of individual LDs revealed strikingly different coverage distributions between the two cell lines. While a prominent population of LDs in WT cells exhibited nearly complete CLSTN3B coverage, this population was largely absent in SEIPIN-deficient cells, in which LDs with limited CLSTN3B coverage predominated (Fig. 3B). These observations indicate that endogenous levels of SEIPIN are sufficient to support extensive CLSTN3B association with LD surfaces.

**Figure 3.**
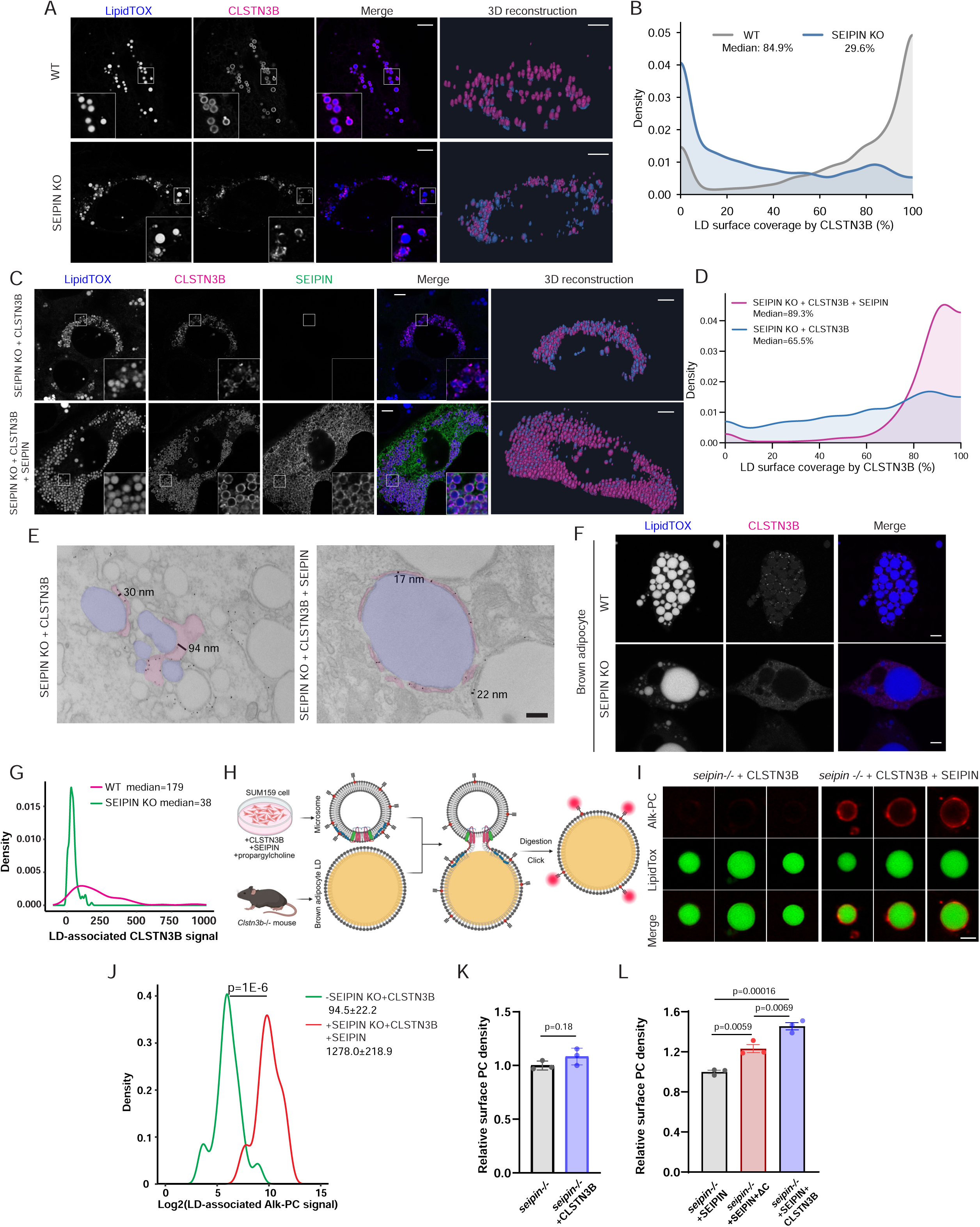
Reciprocal regulation of ER-LD junctional organization and phospholipid trafficking by SEIPIN and CLSTN3B. a, Representative fluorescence images and three-dimensional reconstructions of LDs and LD-associated CLSTN3B in WT and SEIPIN-deficient SUM159 cells expressing CLSTN3B. Boxed regions are shown at higher magnification in the insets. **b,** Density distributions of individual LD surface coverage by CLSTN3B, quantified from three-dimensional reconstructions of cells in **a**. Median surface coverage values are indicated. **c,** Representative fluorescence images and three-dimensional reconstructions of LDs and LD-associated CLSTN3B in SEIPIN-deficient SUM159 cells expressing CLSTN3B with or without SEIPIN reconstitution. Boxed regions are shown at higher magnification in the insets. **d,** Density distributions of individual LD surface coverage by CLSTN3B under the conditions indicated in **c**. **e,** Representative transmission electron micrographs of ER-LD interfaces in SEIPIN-deficient SUM159 cells expressing CLSTN3B with or without SEIPIN reconstitution. LDs and adjacent ER membranes are pseudocolored in blue and pink, respectively. Numbers indicate ER luminal widths at the indicated positions. **f,** Representative fluorescence images of endogenous CLSTN3B and LDs in WT and SEIPIN-deficient primary brown adipocytes. **g,** Density distributions of LD-associated CLSTN3B fluorescence signals in brown adipocytes of the indicated genotypes. Median fluorescence intensities are indicated. **h,** Schematic illustration of the semi-reconstituted phospholipid transfer assay. **i,** Representative fluorescence images of recipient LDs stained with LipidTOX and labeled for microsome-derived Alk-PC following incubation with microsomes of the indicated conditions. **j,** Density distributions of log_2_-transformed LD-associated Alk-PC fluorescence signals from individual recipient LDs in **i** (n = 21 and 18 LDs for the conditions without and with SEIPIN reconstitution, respectively). Mean ± s.e.m. of untransformed fluorescence signals are indicated. **k,** Relative LD surface PC density in SEIPIN-deficient SUM159 cells with or without CLSTN3B expression. **l,** Relative LD surface PC density in SEIPIN-reconstituted SUM159 cells expressing empty vector, CLSTN3B ΔC lacking its C-terminal ER luminal domain, or full-length CLSTN3B. Data in **k,l** are presented as mean ± s.e.m. (n = 3 biological replicates), with individual replicates indicated by dots. Statistical significance was determined using one-way ANOVA followed by Tukey’s multiple-comparison test (**j,l**) or two-sided unpaired Student’s t-test (**k**). Scale bars, 5 µm (**a,c,f**), 200 nm (**e**) and 2 µm (**i**).

To further establish that the impaired CLSTN3B coverage was attributable to SEIPIN deficiency, we acutely restored SEIPIN expression in SEIPIN-deficient cells. Remarkably, SEIPIN reconstitution restored extensive and continuous CLSTN3B coverage of individual LDs, shifting the coverage distribution toward nearly complete surface association (Fig. 3C, D). Ultrastructural analysis further revealed that CLSTN3B expression in the absence of SEIPIN resulted in restricted ER-LD contacts accompanied by pronounced dilation of ER membranes adjacent to LDs. Restoration of SEIPIN expression alleviated this membrane deformation and promoted extensive, closely apposed ER-LD interfaces (Fig. 3E). Expressing the C1 hybrid mutant with impaired SEIPIN interaction similarly resulted in reduced coverage of LD surfaces and pronounced dilation of the ER lumen in contact with LD. (Fig. S3A-D). Lastly, we verified these findings in brown adipocytes expressing endogenous levels of CLSTN3B and SEIPIN. Whereas multiple CLSTN3B puncta associated with LD are frequently observed, these signals were strongly diminished in SEIPIN-deficient brown adipocytes (Fig. 3F-G). Together with our observations that CLSTN3B promotes the recruitment of multiple SEIPIN assemblies to individual LDs, these findings reveal a reciprocal functional relationship between the two proteins, whereby SEIPIN facilitates the expansion and stabilization of CLSTN3B-mediated ER-LD junctions as LDs grow.

Having established the structural cooperation between SEIPIN and CLSTN3B, we next investigated its functional significance for LD maturation. Aligning with our previous work, we hypothesized that SEIPIN facilitates the formation of CLSTN3B-mediated ER-LD junctions conducive to phospholipid diffusion from the ER membrane to the LD surface monolayer during LD expansion. To test this hypothesis independently of LD biogenesis, we employed a semi-reconstituted phospholipid transfer assay in which ER-derived microsomes and pre-existing LDs were isolated separately, as described previously^39^. Briefly, microsomes were prepared from SUM159-derived cells supplemented with propargyl-choline to metabolically label newly synthesized phosphatidylcholine (Alk-PC), whereas recipient LDs were isolated from the brown adipose tissue of *Clstn3b* KO mice. Following incubation of microsomes with LDs, the buoyant LD fraction was recovered and subjected to proteinase K digestion and subsequent flotation to remove adherent microsomal membranes, with microsome-derived Alk-PC visualized by click-chemistry labeling with a fluorescent azide (Fig. 3H). This approach allowed us to assess phospholipid exchange between the ER membrane and pre-existing LDs independently of SEIPIN’s established function in LD biogenesis. Whereas LDs incubated with microsomes from SEIPIN-deficient cells expressing CLSTN3B acquired very little Alk-PC, restoration of SEIPIN expression resulted in extensive Alk-PC labeling across the LD surface, with an approximately 13.5-fold increase in LD-associated Alk-PC fluorescence (Fig. 3I-J). Thus, SEIPIN strongly enhances the ability of CLSTN3B to establish functionally competent ER-LD junctions that support phospholipid exchange.

To determine whether this functional cooperation translates into increased phospholipid availability on LD surfaces in cells, we quantified LD surface PC density under different conditions of SEIPIN and CLSTN3B expression using our previously described approach^39^. We estimated the total surface area of each isolated LD preparation by combining biochemical measurements of its total TG content with image-based measurements of individual LD volumes and surface areas, allowing us to estimate of the total LD surface area. Following proteinase K-mediated removal of LD-associated membranes and subsequent flotation, PC abundance was normalized to the calculated total LD surface area, thereby distinguishing changes in phospholipid surface density from those attributable to differences in LD size or abundance.

Consistent with the results of the semi-reconstituted phospholipid transfer assay, CLSTN3B expression in SEIPIN-deficient cells elicited only a modest, statistically nonsignificant increase in LD surface PC density (Fig. 3K). In the presence of reconstituted SEIPIN, however, CLSTN3B increased LD surface PC density by approximately 45%. Notably, both a CLSTN3B mutant lacking its C-terminal ER luminal domain (ΔC) and the C1 hybrid mutant displayed significantly attenuated activity (Fig. 3L and Fig. S3E). These observations further support the functional significance of the ER luminal domain of CLSTN3B in mediating its interaction with SEIPIN.

An important consequence of LD surface maturation is the acquisition of LD-associated proteins that confer functional properties. Our previous LD proteomic analysis revealed significantly reduced levels of PLIN1, CIDEA and CIDEC from LDs isolated from *Clstn3b* KO BAT^39^. Conversely, immunoblotting of LDs isolated from *Clstn3b* Tg BAT revealed increased abundance of both PLIN1 and CIDEA (Fig. S3F). Notably, these two proteins employ distinct mechanisms of LD targeting: PLIN1 accesses LDs through the ER-LD membrane continuum^41^, whereas CIDEA is recruited from the cytosol through an amphipathic helix and interacts with anionic phospholipids^30^. Thus, CLSTN3B may facilitate the acquisition of these proteins through complementary mechanisms, by expanding the ER-LD interfaces available for protein trafficking and by establishing a phospholipid environment conducive to protein recruitment and retention. Collectively, our findings suggest that SEIPIN and CLSTN3B cooperate not simply to maintain physical association between the ER and LDs, but to establish structurally organized and functionally competent junctions that support lipid and protein trafficking necessary for LD surface expansion and maturation. Such cooperation may therefore be important not only for the growth of individual LDs but also for preparing their competence for subsequent assimilation and the consolidation of lipid stores.

### SEIPIN and CLSTN3B cooperate to determine LD population architecture

Having established the structural and functional cooperation between SEIPIN and CLSTN3B at ER-LD junctions, we next sought to determine whether the two proteins make distinct contributions to LD population architecture in adipocytes. To this end, we examined mice lacking adipocyte SEIPIN with or without transgenic overexpression of CLSTN3B. Consistent with previous reports^20,22^, adipocyte-specific SEIPIN ablation resulted in profound adipose tissue atrophy, characterized by markedly reduced BAT, subcutaneous WAT (scWAT), and perigonadal WAT (pgWAT) masses (Fig. 4A-B). Remarkably, CLSTN3B overexpression substantially rescued adipose tissue mass in SEIPIN-deficient mice, restoring BAT mass to approximately WT levels and partially recovering both WAT depots (Fig. 4A-B). Histological examination revealed increased lipid accumulation in both brown and white adipocytes following CLSTN3B overexpression (Fig. 4C), indicating that CLSTN3B retains a substantial capacity to support adipose lipid storage even in the absence of SEIPIN.

**Figure 4.**
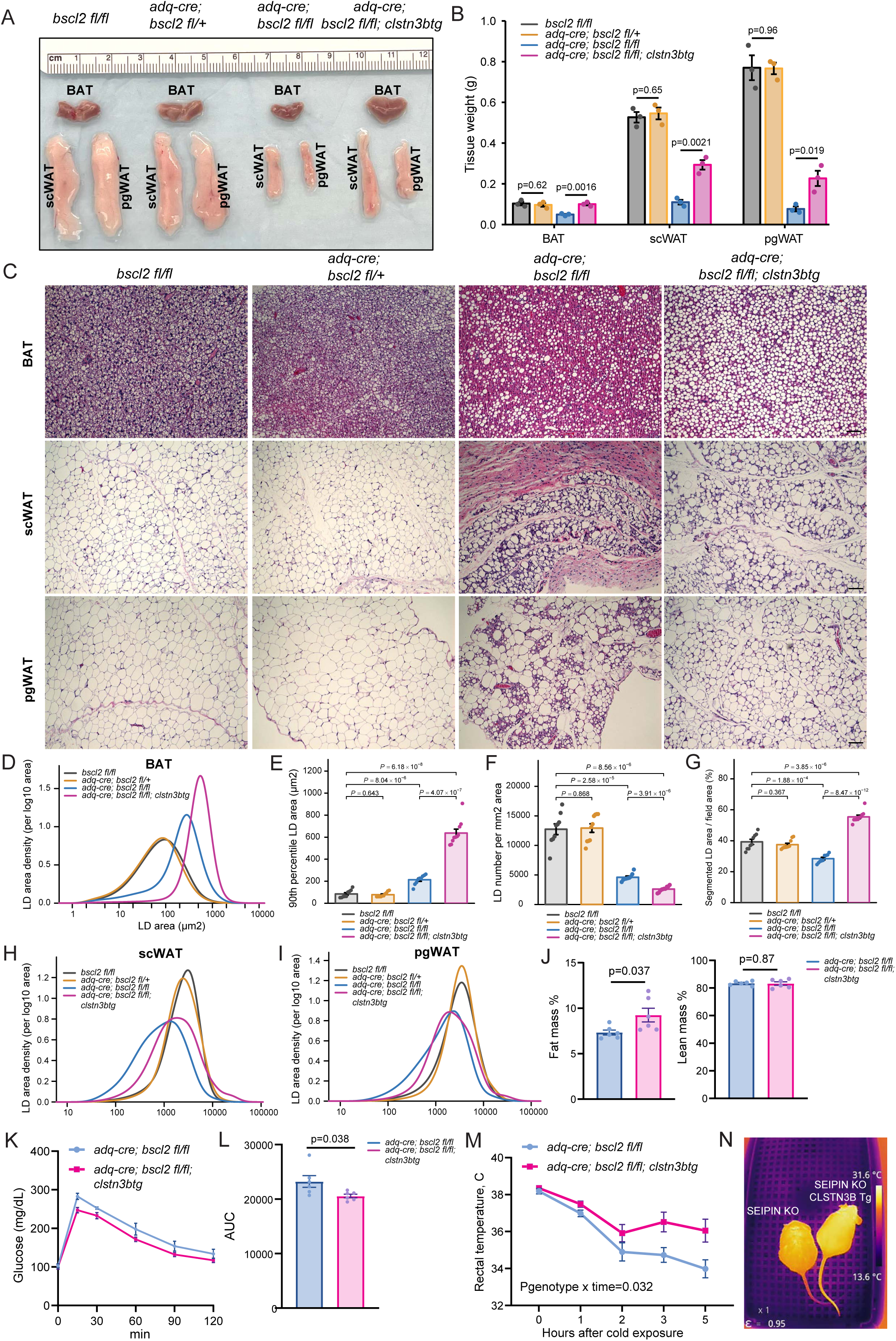
CLSTN3B restores adipose lipid storage and improves physiological function in SEIPIN-deficient mice. a,b, Gross morphology (**a**) and tissue weights (**b**) of BAT, inguinal subcutaneous white adipose tissue (scWAT) and perigonadal white adipose tissue (pgWAT) from *bscl2*^fl/fl^, *adq*-cre; *bscl2*^fl/+^, *adq*-cre; *bscl2*^fl/fl^ and *adq*-cre; *bscl2*^fl/fl^; *clstn3b*^Tg^ mice. (*n *= 3 mice per genotype in **b**). **c,** Representative H&E-stained sections of BAT, scWAT and pgWAT from the indicated genotypes. Scale bars, 100 µm. **d,** Area-weighted LD size distributions in BAT. **e-g,** Quantification of BAT LD morphology, showing the 90th percentile LD area (**e**), LD number per mm^2^ analyzed field area (**f**) and segmented LD area as a percentage of analyzed field area (**g**). **h,i,** Area-weighted LD size distributions in scWAT (**h**) and pgWAT (**i**). In the genotype order shown in **a**, *n *= 9, 10, 9 and 10 histological fields for BAT (**d-g**), 8, 7, 9 and 7 for scWAT (**h**) and 8, 7, 7 and 11 for pgWAT (**i**). **j,** Whole-body fat mass and lean mass percentages in *adq*-cre; *bscl2*^fl/fl^ and *adq*-cre; *bscl2*^fl/fl^; *clstn3b*^Tg^ mice. **k,l,** Glucose tolerance test (**k**) and corresponding area under the curve (AUC) quantification (**l**) in *adq*-cre; *bscl2*^fl/fl^ and *adq*-cre; *bscl2*^fl/fl^; *clstn3b*^Tg^ mice. **m,** Rectal temperature during acute cold exposure. Statistical analysis of the genotype × time interaction is indicated. (*n* = 6 mice per genotype in **j-m**). **n,** Representative infrared thermographic image after 5 h cold exposure. Data are mean ± s.e.m. Statistical significance was assessed using two-sided unpaired Student’s *t*-tests (**b, j, l**), two-sided unpaired Welch’s *t*-tests with Holm correction for four planned comparisons per outcome (**e-g**) and two-way repeated-measures ANOVA with time as the repeated factor and sphericity assumed (**m**, genotype × time interaction). Exact *P* values are indicated in the plots.

Strikingly, the restoration of BAT lipid storage was accompanied by a further deviation from the characteristic multilocular architecture of brown adipocytes. Quantitative analysis of LD morphology revealed that SEIPIN deficiency resulted in a pronounced rightward shift in the area-weighted LD size distribution, an increase in the 90th percentile LD area, and a marked reduction in LD number per unit tissue area. These changes were accompanied by a reduction in the fraction of tissue area occupied by LDs (Fig. 4D-G). Thus, despite the enlargement of individual LDs, the markedly diminished LD population in SEIPIN-deficient BAT was associated with reduced overall lipid storage. CLSTN3B overexpression further accentuated the rightward shift in LD size distribution, increasing the 90th percentile LD area by approximately threefold relative to SEIPIN-deficient BAT while further reducing LD number density. Nevertheless, the fraction of tissue area occupied by LDs nearly doubled and exceeded that of WT BAT, resulting in a remarkably uniform monolocular morphology (Fig. 4C-G). Thus, CLSTN3B restored BAT lipid storage not by replenishing the number of LDs, but by promoting the extensive expansion of a further diminished LD population.

The LD architecture of WAT exhibited a distinct response to these genetic manipulations. In contrast to BAT, SEIPIN deficiency shifted the area-weighted LD size distributions in both scWAT and pgWAT toward smaller sizes and broadened their distributions, consistent with impaired LD expansion and the heterogeneous adipocyte morphology observed histologically (Fig. 4H-I). CLSTN3B overexpression partially reversed this shift in scWAT and pgWAT, consistent with increasing the mass of both depots (Fig. 4B, C, H, and I). These observations suggest that although CLSTN3B promotes lipid storage in both brown and white adipocytes, its actual impact on the resulting LD population architecture is depot-dependent.

We next asked whether the restoration of adipose lipid stores was accompanied by improved physiological function. Body composition analysis revealed a significant increase in whole-body fat mass percentage in SEIPIN-deficient mice expressing the CLSTN3B transgene, without a significant change in lean mass percentage (Fig. 4J). These mice also exhibited improved glucose tolerance, as evidenced by a significant reduction in the area under the glucose excursion curve (Fig. 4K-L), consistent with an enhanced capacity of adipose tissue to accommodate lipid storage and maintain systemic metabolic homeostasis. In an acute cold tolerance test, SEIPIN-deficient mice exhibited a progressive decline in body temperature. Notably, CLSTN3B overexpression attenuated this decline, with the difference in rectal temperature between the two genotypes becoming increasingly pronounced over the course of cold exposure (Fig. 4M). Infrared thermography further illustrated improved temperature maintenance in SEIPIN-deficient mice expressing the CLSTN3B transgene (Fig. 4N). Thus, CLSTN3B-mediated restoration of adipose lipid stores in the absence of SEIPIN was associated with improvements in both systemic glucose homeostasis and cold tolerance. Remarkably, the improvement in cold tolerance occurred despite the further loss of multilocular LD organization in brown adipocytes, suggesting that restoration of the characteristic multilocular architecture is not a prerequisite for functional improvement in SEIPIN-deficient BAT.

Consistent with the improved capacity for adipose lipid storage, CLSTN3B overexpression ameliorated hepatic lipid accumulation in adipocyte-specific SEIPIN-deficient mice, as evidenced by histological examination and a significant reduction in hepatic TAG content (Fig. S4A-B). Hepatic glycogen content exhibited a similar trend across genotypes, although the differences did not reach statistical significance (Fig. S4C). These findings further support the physiological importance of CLSTN3B-mediated restoration of adipose lipid storage in maintaining systemic metabolic homeostasis.

Together, these findings reveal distinct but complementary contributions of SEIPIN and CLSTN3B to adipocyte LD population architecture. The ability of CLSTN3B to restore BAT lipid storage in the absence of SEIPIN, while further reducing LD number density, functionally uncouples the capacity for LD expansion from the capacity to maintain multilocularity. This phenotype is particularly notable given that CLSTN3B overexpression in SEIPIN-sufficient brown adipocytes promotes a highly polarized LD population in which numerous small LDs coexist with a few exceptionally large droplets. In light of previous findings that pre-existing large LDs suppress the establishment of nascent LDs through TG sequestration and Ostwald ripening (Salo et al., 2019; Deo et al., 2026), the nearly uniform monolocularity observed in SEIPIN-deficient BAT upon CLSTN3B overexpression suggests that, without SEIPIN-dependent LD replenishment, lipid stores become almost absolutely consolidated into dominant LDs. Thus, whereas CLSTN3B retains a substantial capacity to support LD expansion and lipid consolidation in the absence of SEIPIN, the maintenance of multilocularity appears to require SEIPIN to counterbalance this intrinsically favorable process through the generation of new LDs. These observations raise the possibility that the dynamic architecture of brown adipocytes emerges from the balance between LD replenishment and consolidation, rather than simply from the suppression or activation of LD fusion.

### Time-resolved analysis reveals distinct roles of SEIPIN and CLSTN3B in LD replenishment and consolidation

Having established that the capacity for LD expansion and lipid storage can be functionally uncoupled from the maintenance of multilocularity, we next sought to delineate the respective contributions of SEIPIN and CLSTN3B to LD replenishment and consolidation. For this purpose, we examined the temporal changes in LD number and size distribution in freshly isolated primary brown adipocytes following NE stimulation and subsequent washout.

We performed three-dimensional reconstruction and quantitative analysis of a total of more than 110,000 LDs in WT, CLSTN3B-deficient KO, CLSTN3B-trasgenic, SEIPIN-deficient and SEIPIN-deficient/CLSTN3B-transgenic cells, before NE treatment (day -1), immediately following NE treatment (day 0), and at days 1, 3 and 5 following NE withdrawal (Fig. 5A).

**Figure 5.**
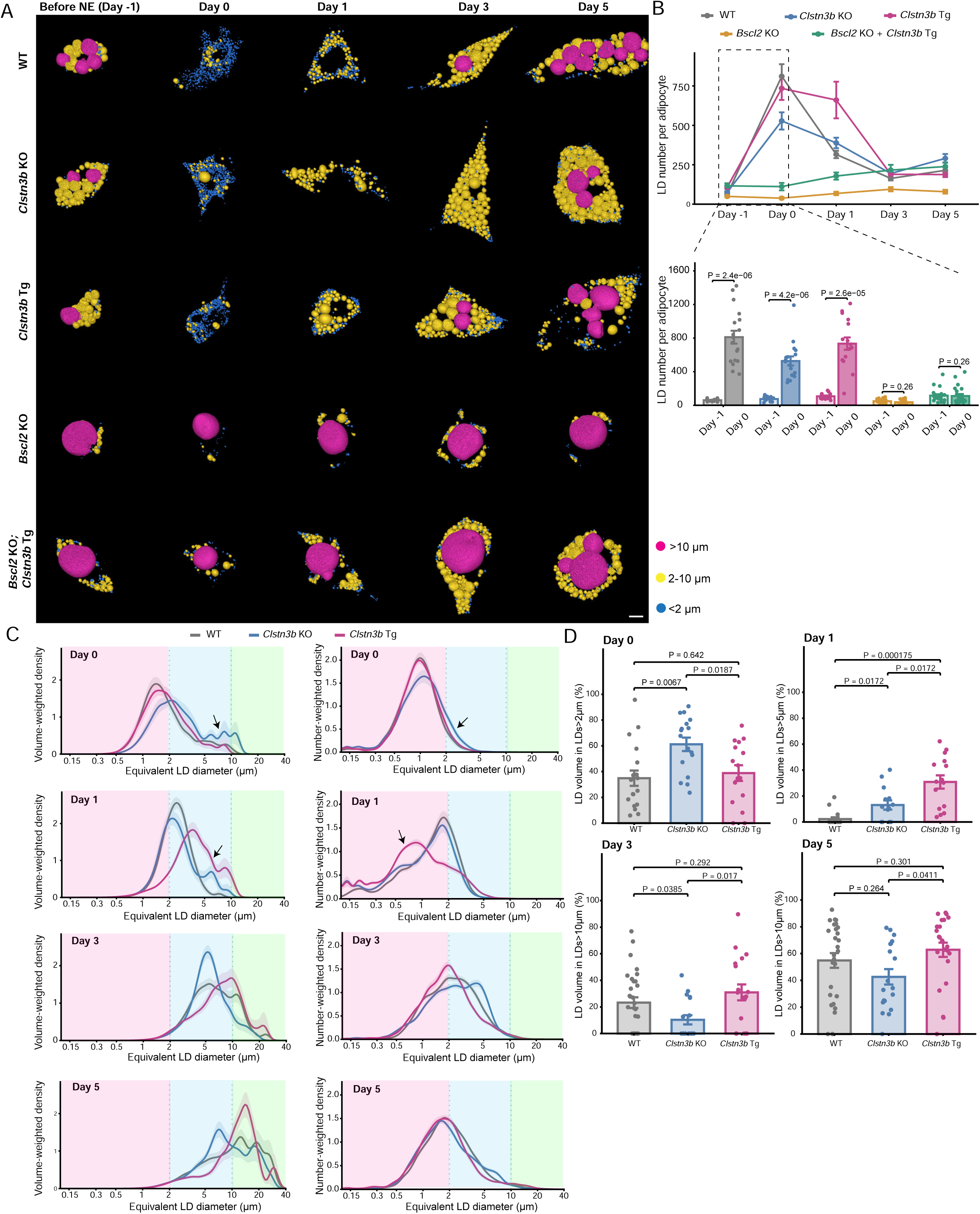
Temporal remodeling of the LD population in brown adipocytes following norepinephrine stimulation and withdrawal. a, Representative three-dimensional reconstructions of LDs in primary brown adipocytes of the indicated genotypes before norepinephrine (NE) stimulation (day −1), immediately following NE withdrawal (day 0) and at days 1, 3 and 5 following NE withdrawal. Individual LDs are color-coded according to their equivalent diameters: blue, <2 µm; yellow, 2-10 µm; magenta, ≥10 µm. All reconstructions are displayed at the same magnification. Scale bar, 10 µm. **b,** Quantification of LD number per adipocyte at the indicated time points (top) and comparison of LD number before and immediately following NE stimulation (bottom). Sample sizes for days −1, 0, 1, 3 and 5, respectively, were 17, 18, 17, 31 and 27 adipocytes for WT; 16, 17, 14, 18 and 19 for *Clstn3b* KO; 13, 16, 15, 19 and 24 for *Clstn3b* Tg; 24, 18, 20, 26 and 22 for *Bscl2* KO; and 23, 21, 25, 19 and 23 for *Bscl2* KO; *Clstn3b* Tg. **c,** Volume-weighted (left) and number-weighted (right) distributions of equivalent LD diameters in WT, *Clstn3b* KO and *Clstn3b* Tg brown adipocytes at days 0, 1, 3 and 5 following NE withdrawal. Distributions were normalized within individual adipocytes and averaged across adipocytes with equal weighting. Solid lines and shaded bands represent mean and s.e.m., respectively. Pink, blue and green backgrounds denote LD diameter ranges of <2 µm, 2-10 µm and ≥10 µm, respectively. Arrows indicate selected features of the distribution profiles. **d,** Percentage of total LD volume contributed by LDs with equivalent diameters ≥2 µm at day 0, ≥5 µm at day 1 and ≥10 µm at days 3 and 5, calculated for individual adipocytes. Sample sizes in **c,d** are as indicated in **b** for the corresponding genotypes and time points. Data in **b,d** are presented as mean ± s.e.m., with each dot representing an individual adipocyte. Statistical significance was determined using two-sided unpaired Mann-Whitney U-tests with Holm correction across genotypes in **b** and two-sided unpaired Welch’s t-tests with Holm correction for multiple comparisons within each time point in **d**.

NE stimulation elicited a dramatic increase in LD number in all three SEIPIN-proficient genotypes, with the mean number of LDs per adipocyte increasing by approximately 7-13-fold. This increase was largely attributable to the emergence of numerous small LDs, which we and others showed to be driven by *de novo* LD biogenesis from re-esterification of fatty acids released during stimulated lipolysis^39,42,43^. In striking contrast, SEIPIN-deficient adipocytes failed to exhibit an appreciable increase in LD number following NE stimulation (Fig. 5B-C). Although CLSTN3B overexpression modestly increased LD abundance in SEIPIN-deficient adipocytes both before and after NE treatment, it failed to restore the NE-induced increase in LD number (Fig. 5B). Accordingly, in both SEIPIN-deficient genotypes, the vast majority of stored lipid volume remained concentrated in large LDs immediately following NE treatment and throughout the subsequent recovery period (Fig. S5). These observations indicate that SEIPIN is critical for the efficient establishment of a new LD population during stimulated lipolysis and that CLSTN3B, despite its ability to promote lipid storage in the absence of SEIPIN, cannot compensate for this function. The preferential retention of lipid stores within large LDs in both SEIPIN-deficient genotypes is consistent with the notion that SEIPIN enables brown adipocytes to overcome the intrinsic tendency of neutral lipids to partition into pre-existing large LDs, thereby permitting the establishment of multilocularity.

We next focused on the three SEIPIN-proficient genotypes to investigate how CLSTN3B influences the remodeling of the newly established LD population. To distinguish changes in the numerical composition of the LD population from the redistribution of stored lipids among differently sized LDs, we examined both number-weighted and volume-weighted LD diameter distributions at each time point, as shown in Fig. 1N and Q.

Immediately after NE washout (Day 0), WT and CLSTN3B-overexpressing adipocytes exhibited remarkably similar LD size distributions, characterized by an abundance of small LDs that collectively accounted for a substantial proportion of total cellular LD volume. In contrast, CLSTN3B-deficient adipocytes contained fewer small LDs and exhibited a broader volume-weighted size distribution extending towards the intermediate-size range (Fig. 5C, arrows in Day 0 graphs). Whereas LDs smaller than 2 µm accounted for approximately 65% and 61% of total LD volume in WT and CLSTN3B-transgenic adipocytes, respectively, they accounted for only 39% in CLSTN3B-deficient adipocytes (Fig. 5D). The greater abundance of small LDs and the preferential retention of lipid volume within this population in WT and CLSTN3B-transgenic adipocytes suggest that CLSTN3B helps stabilize newly formed LDs against premature assimilation. Conversely, the early redistribution of lipid volume towards intermediate-sized LDs in CLSTN3B-deficient adipocytes is suggestive of premature LD fusion, although the attenuated lipolytic responsiveness of those cells may have partially contributed to this phenotype.

A distinct pattern of LD population remodeling emerged by day 1 following NE withdrawal. Despite their initially similar LD size distributions, CLSTN3B-overexpressing adipocytes retained a substantially larger population of small LDs than WT adipocytes while simultaneously exhibiting a pronounced rightward shift in the volume-weighted size distribution (Fig. 5C, arrows in the Day 1 plots). Indeed, the volume-weighted mean LD diameter was considerably greater in CLSTN3B-overexpressing adipocytes (4.31 µm) than in WT (2.53 µm) or CLSTN3B-deficient (2.90 µm) adipocytes. Thus, CLSTN3B overexpression did not simply promote or suppress LD enlargement uniformly across the population but instead accentuated LD size polarization, allowing an abundant population of small LDs to coexist with a minor yet rapidly expanding population of larger LDs. Notably, day 1 represented a distinct temporal window during which WT adipocytes lagged behind both CLSTN3B-deficient and CLSTN3B-overexpressing adipocytes in LD enlargement, as evidenced by the significantly lower proportion of total LD volume contained within LDs ≥5 µm (Fig. 5D, Day 1 graph). This nonmonotonic relationship between CLSTN3B expression and LD enlargement suggests that the accelerated enlargement observed in CLSTN3B-deficient and CLSTN3B-overexpressing adipocytes reflects mechanistically distinct processes. Whereas endogenous CLSTN3B may protect immature LDs from premature assimilation in WT adipocytes, its expression at physiological levels may not support LD maturation and subsequent assimilation as rapidly as in CLSTN3B-overexpressing adipocytes, thereby delaying the emergence of supersized LDs.

By day 3, the consequences of these distinct early remodeling patterns became increasingly apparent. CLSTN3B-deficient adipocytes exhibited a prominent accumulation of intermediate-sized LDs, with their volume-weighted size distribution characterized by a relatively narrow peak in the intermediate-size range (Fig. 5C). Conversely, the proportion of total LD volume contained within LDs larger than or equal to 10 µm was lowest in CLSTN3B-deficient adipocytes (10.3%), intermediate in WT adipocytes (23.2%) and highest in CLSTN3B-overexpressing adipocytes (30.9%) (Fig. 5D). Notably, at least half of the CLSTN3B-deficient adipocytes had yet to develop any LDs reaching 10 µm in diameter, suggesting a delayed transition towards an LD architecture dominated by large LDs (Fig. 5D). Thus, despite the earlier redistribution of lipid volume toward relatively large LDs immediately following NE treatment, CLSTN3B-deficient adipocytes subsequently exhibited less efficient progression beyond the intermediate-size stage. These observations raise the possibility that premature enlargement, by depleting the population of small LDs before the emergence of dominant LDs, limits the establishment of the size disparity kinetically favorable for subsequent directional lipid transfer.

By day 5, substantial LD enlargement had occurred in all three genotypes. Although their number-weighted LD size distributions became increasingly similar, the volume-weighted distributions revealed persistent differences in the partitioning of stored lipids (Fig. 5C). CLSTN3B-overexpressing adipocytes exhibited the greatest concentration of lipid volume within large LDs, whereas CLSTN3B-deficient adipocytes retained a greater proportion of lipid volume within the intermediate-size range, with WT adipocytes exhibiting an intermediate phenotype (Fig. 5C). LDs larger than or equal to 10 µm accounted for approximately 63%, 55% and 43% of total LD volume in CLSTN3B-overexpressing, WT and CLSTN3B-deficient adipocytes, respectively (Fig. 5D).

Collectively, these temporal analyses reveal distinct but complementary contributions of SEIPIN and CLSTN3B to the dynamic regulation of LD consolidation. Whereas SEIPIN is required for the efficient establishment of a new population of small LDs during stimulated lipolysis, thereby counterbalancing the tendency of lipid stores to consolidate into pre-existing large LDs, CLSTN3B governs the subsequent remodeling of this newly established LD population. Notably, the accelerated initial enlargement of LDs in CLSTN3B-deficient adipocytes does not translate into more efficient eventual consolidation but instead leads to the preferential accumulation of intermediate-sized LDs. Conversely, CLSTN3B overexpression initially favors the preservation of numerous small LDs alongside the rapid expansion of a subset of LDs, followed by more extensive partitioning of stored lipids into dominant large LDs. These observations suggest that efficient LD consolidation requires not simply the activation of assimilation but also the temporal restraint of premature assimilation to allow the establishment of sufficient LD size disparity. Thus, whereas SEIPIN counteracts lipid consolidation to enable the establishment of multilocularity, CLSTN3B may restrain premature consolidation to facilitate the subsequent transition toward monolocularity.

### Premature LD enlargement in CLSTN3B-deficient adipocytes is predominantly CIDE-dependent

Our temporal analysis of LD population remodeling in primary brown adipocytes following NE withdrawal revealed that CLSTN3B deficiency resulted in more rapid initial LD enlargement and a reduced number of small LDs (Fig. 5B), suggesting premature fusion. In addition to ER-mediated Ostwald ripening, LD consolidation can occur through two mechanistically distinct processes: CIDE-mediated directional lipid transfer, which facilitates the assimilation of smaller LDs into larger ones^23^, and spontaneous coalescence resulting from insufficient stabilization of the LD surface^44^. Our previous demonstration that LDs from CLSTN3B-deficient adipocytes exhibit impaired phospholipid and protein coverage raises the possibility that these LDs may be particularly susceptible to spontaneous coalescence^39^. Alternatively, a previous study reported that CLSTN3B inhibits CIDE-mediated LD fusion^38^, suggesting that CLSTN3B deficiency may lead to premature activation of CIDE-mediated lipid transfer. To distinguish between these possibilities, we acutely depleted both CIDEA and CIDEC in WT and CLSTN3B-deficient brown adipocytes using magnetic nanoparticle-mediated delivery of Cas9 and guide RNAs targeting *Cidea* and *Cidec* into BAT-derived SVF cells. mCherry-positive cells were readily identified within mixed cultures and exhibited a striking reduction in LD size in both WT and *Clstn3b* KO backgrounds relative to neighboring untransfected adipocytes (Fig. S6A-B).

Quantitative 3D reconstruction revealed that acute depletion of CIDEA and CIDEC virtually eliminated the population of larger LDs in both genetic backgrounds, resulting in a dramatic redistribution of lipid volume toward small LDs (Fig. S6C). In WT adipocytes, CIDE depletion reduced the pooled volume-weighted median LD diameter from 4.36 µm to 0.85 µm and decreased the fraction of lipid volume residing in LDs >2 µm from 82.5% to 6.7%. Similarly, in *Clstn3b* KO adipocytes, CIDE depletion reduced the pooled volume-weighted median LD diameter from 7.28 µm to 1.10 µm and decreased the fraction of lipid volume residing in LDs >2 µm from 91.5% to 14.8%. Thus, LD enlargement in CLSTN3B-deficient adipocytes remained overwhelmingly dependent on CIDE proteins, arguing against spontaneous coalescence as the principal mechanism underlying the preferential accumulation of intermediate-sized LDs.

Nevertheless, following CIDE depletion, LD size remained modestly but significantly greater in CLSTN3B-deficient adipocytes than in WT adipocytes (1.152 ± 0.170 µm versus 0.853 ± 0.087 µm, respectively; Fig. S6D). This residual enlargement is consistent with the possibility that insufficient surface coverage renders CLSTN3B-deficient LDs more susceptible to spontaneous coalescence. However, the magnitude of this effect was substantially smaller than that of CIDE-dependent enlargement. Together, these findings identify CIDE-mediated lipid transfer as the predominant mechanism contributing to LD enlargement in CLSTN3B-deficient adipocytes and support the interpretation that the accelerated initial enlargement observed following NE withdrawal reflects premature CIDE-mediated assimilation. Given that this accelerated initial enlargement is accompanied by less efficient subsequent consolidation (Fig. 5), these observations suggest that the timing of CIDE activation may be critical for the efficient remodeling of LD populations.

### Phosphatidylserine differentially regulates CIDEA recruitment and activation

At first glance, the premature CIDE-dependent LD enlargement observed in CLSTN3B-deficient adipocytes is consistent with a previous report that CLSTN3B inhibits CIDE-mediated LD fusion^38^. However, a simple inhibitory model cannot readily account for several key observations. First, under multiple experimental and physiological conditions, CLSTN3B overexpression promoted the eventual assimilation of LDs into a single dominant LD, a process indicative of efficient CIDE-mediated lipid transfer. Indeed, our temporal analysis revealed that although CLSTN3B deficiency accelerated initial LD enlargement, it compromised subsequent assimilation, whereas CLSTN3B overexpression favored early size polarization and the eventual consolidation of lipid within dominant large LDs. Second, as described above, CLSTN3B positively regulates the abundance of LD-associated CIDE proteins. These seemingly paradoxical observations led us to hypothesize that CLSTN3B-dependent LD surface maturation differentially regulates the recruitment and activation of CIDE proteins.

Given the importance of CLSTN3B in maintaining the phospholipid composition of the LD surface, we next investigated whether specific phospholipid species mediate these distinct regulatory effects. We previously demonstrated that the arginine-rich segment of CLSTN3B preferentially interacts with anionic phospholipids to facilitate ER-LD membrane bridging^39^. We therefore examined whether CLSTN3B influences the phospholipid headgroup composition of LDs. Quantitative phospholipid analysis revealed a pronounced and selective reduction in the relative abundance of phosphatidylserine (PS) by 51.6% on CLSTN3B-deficient LDs, accompanied by a modest increase in phosphatidylinositol (PI), whereas the relative abundance of the two major phospholipid species, phosphatidylcholine (PC) and phosphatidylethanolamine (PE), remained largely unchanged (Fig. 6A). Lipid strip assay revealed preferential association of purified CLSTN3B with several anionic phospholipids, including PS, phosphatidic acid (PA), phosphatidylglycerol (PG), and phosphoinositides (Fig. 6B). Unlike the relatively minor PA and individual phosphoinositide species, PS constitutes a substantial fraction of LD surface phospholipids, making its depletion potentially consequential for CIDE recruitment and organization. Indeed, previous studies have found direction between CIDE proteins and PS^30,37^, raising the possibility that PS regulates not only the association of CIDE proteins with LDs but also their functional organization on the LD surface.

**Figure 6.**
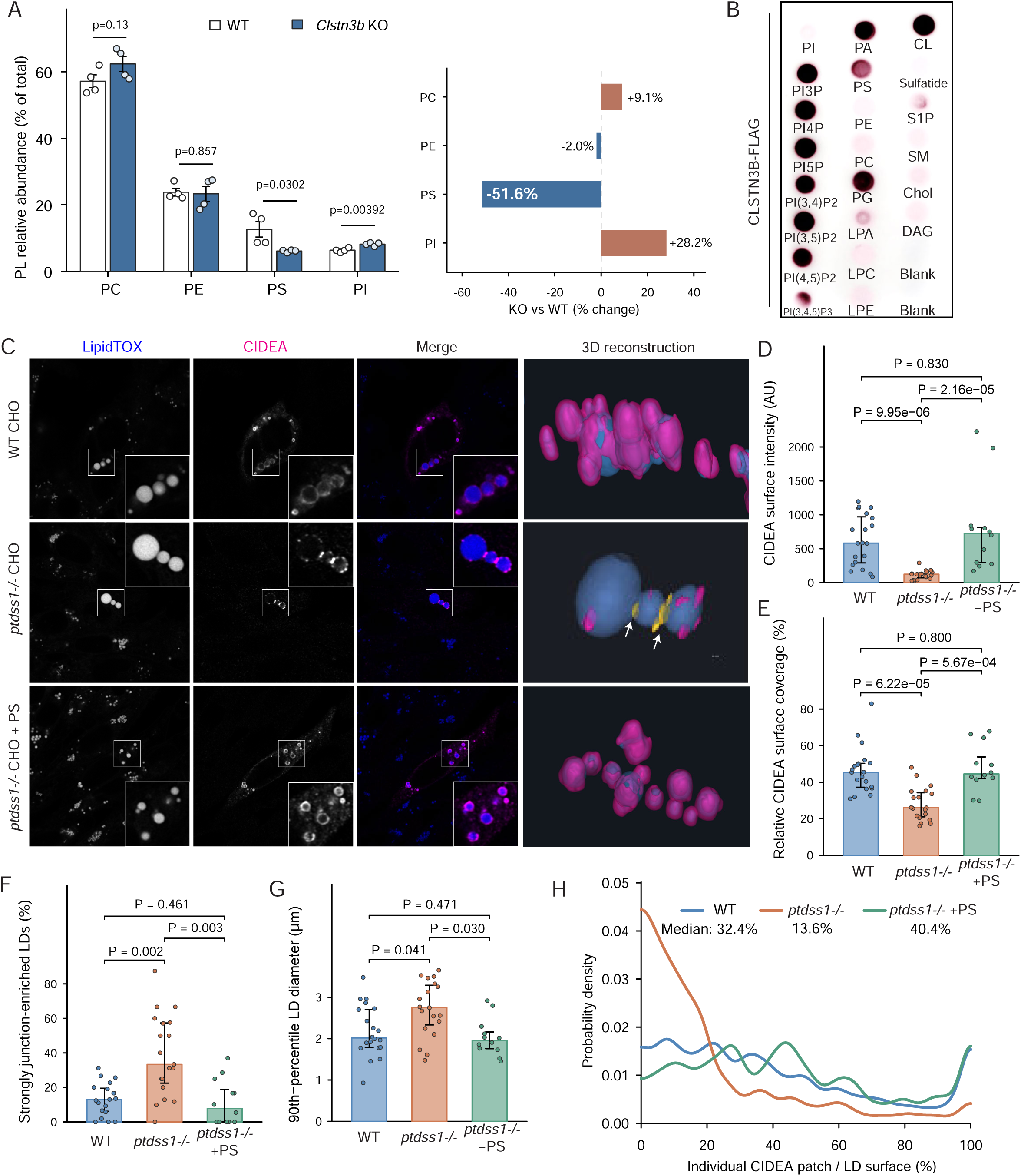
Phosphatidylserine regulates CIDEA recruitment and spatial organization on lipid droplet surfaces. a, Relative abundance of the four major phospholipid (PL) classes on LDs isolated from WT and *Clstn3b* KO brown adipose tissue (BAT), expressed as a molar percentage of total PL abundance (left). Molar percentage changes in the relative abundance of individual PL classes in *Clstn3b* KO LDs compared with WT LDs are shown on the right. PC, phosphatidylcholine; PE, phosphatidylethanolamine; PS, phosphatidylserine; PI, phosphatidylinositol. Data are mean ± s.e.m. (n = 4 mice per genotype). Statistical significance was determined using two-sided unpaired Student’s t-tests. **b,** Lipid strip assay showing the binding of purified recombinant CLSTN3B to the indicated immobilized lipid species. **c,** Representative fluorescence microscopy images and corresponding three-dimensional reconstructions of LDs (blue) and associated CIDEA (magenta) in WT CHO cells and *Ptdss1*⁻/⁻ CHO cells with or without PS supplementation. LDs were stained with LipidTOX. Insets show magnified views of the indicated regions. Yellow regions and arrows highlight CIDEA accumulation at LD-LD junctions. Scale bar, 5 µm (fluorescence images) and 2 µm (three-dimensional reconstruction). **d,** Surface-area-weighted CIDEA fluorescence intensity on LD surfaces. AU, arbitrary units. **e,** Relative CIDEA surface coverage, determined by quantifying the fraction of the LD surface occupied by CIDEA signal above an LD-specific relative intensity threshold. **f,** Percentage of LDs exhibiting strong junctional CIDEA enrichment, defined as greater than twofold enrichment of CIDEA fluorescence intensity at LD-LD junctions relative to the non-junctional surface of the same LD. **g,** 90th percentile LD diameter. **h,** Area-weighted probability density distributions of individual contiguous CIDEA patches, with patch size expressed as a percentage of the total surface area of the associated LD. Individual patches were weighted by their surface area, and density distributions from individual imaging fields were averaged with equal weighting. The medians of the resulting distributions are indicated. In d-g, each dot represents an individual imaging field (n = 20, 19 and 12 fields for WT, *Ptdss1*⁻/⁻ and PS-supplemented *Ptdss1*⁻/⁻ cells, respectively). Data in d-g are presented as median with interquartile range. Statistical significance in d-g was determined using two-sided Wilcoxon rank-sum tests with Holm correction for multiple comparisons. Exact P values are indicated.

To investigate this possibility, we employed a previously characterized phosphatidylserine synthase 1 (PTDSS1)-deficient CHO-K1 cell line with markedly reduced cellular PS abundance^45^. We expressed CIDEA-FLAG in parental and *ptdss1*−/− cells and induced LD formation by oleic acid supplementation. LDs from non-transfected WT or *ptdss1*−/− cells showed comparable sizes, indicating PTDSS1-deficiency does not enlarge LD size on its own (Fig. S7). CIDEA expression significantly increased LD size and reduced LD numbers and in both backgrounds, confirming its ability to promote LD fusion (Fig. S7).

Strikingly, CIDEA exhibited distinct spatial distributions on LDs in parental and *ptdss1*−/− cells. In parental cells, CIDEA extensively decorated LD surfaces, frequently exhibiting nearly continuous circumferential staining. In contrast, CIDEA association with the broader LD surface was markedly reduced in *ptdss1*−/− cells, with the remaining CIDEA concentrated into discrete puncta, many of which were located at LD-LD interfaces. Three-dimensional reconstruction of individual LDs and their associated CIDEA signals further illustrated this striking transition from extensive surface wrapping to spatially restricted assemblies (Fig. 6C). To quantitatively characterize these differences, we developed an image analysis pipeline that reconstructs individual LD surfaces from confocal Z-stacks and maps the intensity and spatial distribution of surface-associated CIDEA. This analysis revealed an approximately 79% reduction in surface-area-normalized CIDEA fluorescence in *ptdss1*−/− cells (Fig. 6D). To distinguish changes in spatial organization from differences in overall CIDEA abundance, we further quantified CIDEA surface coverage using an intensity threshold normalized to the fluorescence intensity distribution of each individual LD. Relative CIDEA surface coverage was markedly reduced in *ptdss1*−/− cells (Fig. 6E), whereas the proportion of LDs exhibiting strong CIDEA enrichment at LD-LD interfaces increased approximately 2.6-fold (Fig. 6F). These changes were accompanied by a significant increase in the 90th-percentile LD diameter (Fig. 6G), consistent with enhanced CIDEA-mediated fusion despite diminished overall CIDEA association with LDs.

To further characterize the spatial organization of CIDEA independently of its association with existing LD-LD interfaces, we identified individual continuous CIDEA-positive domains on reconstructed LD surfaces and quantified the fraction of the LD surface occupied by each domain. This analysis revealed a pronounced redistribution of CIDEA from extensive surface domains toward small, spatially restricted patches in *ptdss1*−/− cells (Fig. 6H). Notably, multiple discrete CIDEA puncta were frequently observed on enlarged LDs without obvious neighboring LDs, potentially representing persistent CIDEA assemblies following the assimilation of donor LDs. Thus, the punctate distribution of CIDEA may reflect both ongoing and previous LD assimilation events. Importantly, supplementation of *ptdss1*−/− cells with PS completely restored LD-associated CIDEA abundance and extensive surface coverage, reversed the redistribution of CIDEA toward restricted domains, and suppressed both its preferential junctional enrichment and excessive LD enlargement (Fig. 6C-H). These rescue experiments establish PS availability as an important determinant of CIDEA recruitment and spatial organization on LD surfaces.

Together, these findings reveal a dual role for PS in regulating CIDEA: promoting its association with LDs while limiting its partitioning into spatially restricted assemblies associated with lipid transfer. Rather than simply inhibiting CIDEA activity, PS-rich LD surfaces may maintain a broadly distributed pool of CIDEA, allowing LDs to acquire assimilation competence without prematurely engaging in lipid transfer. Conversely, reduced PS availability favors the concentration of a diminished CIDEA pool into discrete domains, especially at LD-LD junctions and potentially accelerating LD assimilation at the expense of coordinated surface maturation. In *Clstn3b* KO adipocytes, reduced PS abundance may therefore contribute to premature fusion of small LDs before the establishment of substantial size disparity. The subsequent consolidation of this relatively homogeneous population of intermediate-sized LDs may be kinetically compromised by both diminished CIDE recruitment and a reduced driving force for directional lipid transfer. Conversely, by promoting LD surface maturation while restraining premature CIDE activation, CLSTN3B favors the establishment of LD size polarization, thereby creating favorable conditions for subsequent assimilation into dominant LDs. These findings identify phospholipid-dependent regulation of CIDEA recruitment and spatial organization as a mechanism through which CLSTN3B may facilitate efficient lipid consolidation by temporally restraining its progression.

## Discussion

The remarkable capacity of brown adipocytes to transition between multilocular and monolocular LD architectures has long been recognized as a morphological hallmark of their adaptation to changing metabolic demands. Given the intrinsic thermodynamic tendency of LDs to consolidate into fewer, larger droplets, this architectural plasticity presents two distinct biophysical challenges: overcoming the dominance of pre-existing large LDs to establish multilocularity and subsequently directing the newly established LD population toward efficient consolidation. Here, we identify a molecular partnership between SEIPIN and CLSTN3B that addresses these challenges through the coordinated regulation of LD nucleation, maturation and assimilation. Our findings support a model in which SEIPIN enables the establishment of nascent LDs from re-esterified fatty acids during stimulated lipolysis, whereas its subsequent cooperation with CLSTN3B establishes an adaptable network of ER-LD junctions that supports phospholipid delivery and the acquisition of LD-associated proteins, including PLIN1 and CIDE proteins. Importantly, LD surface maturation appears to promote the acquisition of assimilation competence while restraining premature engagement of the CIDE machinery in lipid transfer. This temporal separation may allow the establishment of sufficient size disparity among LDs to facilitate their subsequent assimilation. Thus, paradoxically, *both* the establishment of multilocularity and the efficient return toward monolocularity may depend on mechanisms that *restrain* the intrinsic tendency of LDs to consolidate, albeit at distinct stages of population remodeling and through topologically distinct routes of lipid redistribution (Fig. 7). Our findings therefore suggest that adipocyte LD architecture is not simply a consequence of lipid accumulation or mobilization but an actively regulated property that emerges from the interplay between the thermodynamic forces driving LD consolidation and the molecular mechanisms controlling its kinetics.

**Figure 7.**
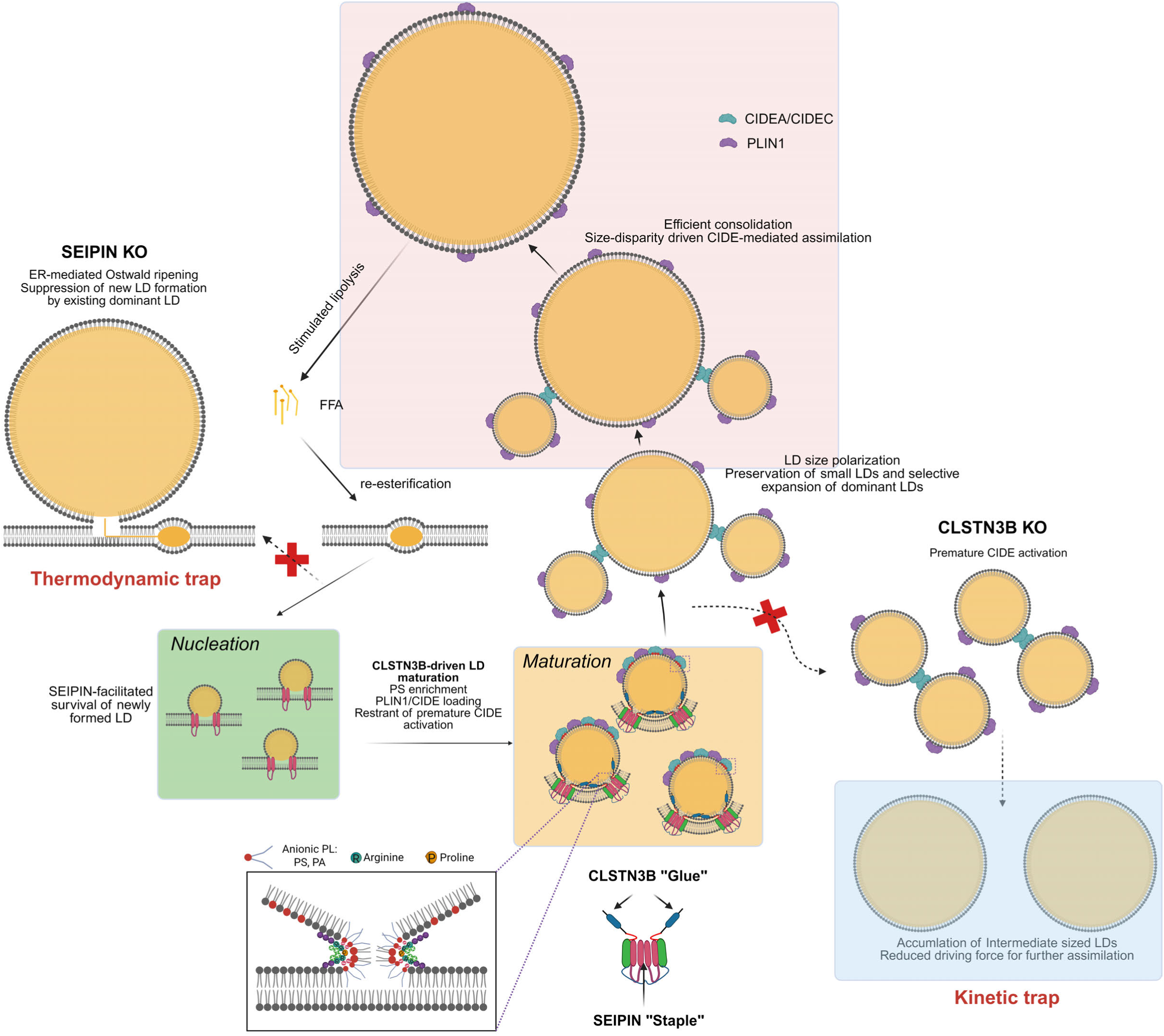
Coordinated regulation of LD consolidation by SEIPIN and CLSTN3B enables adipocyte architectural plasticity. Following stimulated lipolysis and fatty acid re-esterification, SEIPIN stabilizes nascent LDs, protecting them from ER-mediated Ostwald ripening. CLSTN3B cooperates with SEIPIN to stabilize ER-LD junctions, promote PS enrichment and PLIN1/CIDE loading, and restrain premature CIDE activation. This maturation process preserves small LDs while allowing selective expansion of dominant LDs, establishing the size disparity that drives efficient CIDE-mediated assimilation. SEIPIN deficiency creates a thermodynamic trap that suppresses new LD formation, whereas CLSTN3B deficiency creates a kinetic trap in which premature CIDE activation leads to the accumulation of similarly sized intermediate LDs with diminished driving force for further assimilation.

A central implication of our study is that continuous LD nucleation is essential for maintaining the multilocular architecture of brown adipocytes. Previous work showed that pre-existing LDs suppress new LD formation by sequestering TGs and promoting the dissipation of nascent droplets through Ostwald ripening, highlighting the importance of SEIPIN in overcoming the competitive advantage of pre-existing large LD^7,8^. Brown adipocytes appear to exploit this mechanism to continually replenish their population of small LDs through repeated cycles of lipolysis and fatty acid re-esterification, even in the presence of relatively large and mature LDs. Supporting model, SEIPIN deficiency largely abolishes the replenishment of small LDs during stimulated lipolysis, and the characteristic multilocular architecture cannot be restored even when substantial lipid storage capacity is recovered through CLSTN3B overexpression. Thus, the maintenance of multilocularity depends not simply on restricting the enlargement or assimilation of existing LDs, but also on actively establishing new LDs against the thermodynamic advantage of pre-existing large ones (Fig. 7).

Beyond its canonical role in LD nucleation, our finding that CLSTN3B promotes multipoint SEIPIN association with individual LDs raises the possibility that SEIPIN performs additional functions in the expansion and maintenance of exceptionally large LDs. This distinction is particularly relevant to adipocytes, whose LDs reach sizes far exceeding those typically encountered in non-adipocyte cell systems in which much of SEIPIN biology has been investigated. Indeed, multiple SEIPIN puncta have previously been observed in association with enlarged LDs in differentiated human adipocytes^26^. The reciprocal dependence of CLSTN3B and SEIPIN in establishing extensive ER-LD interfaces suggests a “glue-and-staple” model of junctional organization, in which CLSTN3B, through its arginine-rich segment, acts as a molecular glue promoting extensive membrane apposition and continuity, whereas oligomeric SEIPIN complexes serve as discrete molecular staples that reinforce these interfaces. The nearly proportional scaling of SEIPIN puncta with LD surface area in the presence of CLSTN3B suggests an adaptable junctional network that accommodates increasing demands for material exchange during LD expansion. Such multipoint attachment may additionally confer mechanical stability by distributing stresses and limiting local membrane detachment as LD geometry changes.

The importance of these additional functions of SEIPIN is underscored by the progressive and profound WAT atrophy caused by adipocyte-specific SEIPIN deficiency^20^. Unlike brown adipocytes, mature white adipocytes typically contain a single dominant LD, making continuous LD nucleation unlikely to account fully for their requirement for SEIPIN. Instead, the long-term maintenance of exceptionally large LDs may impose unique demands on the structural integrity and trafficking capacity of ER-LD interfaces. In particular, the reduction of LD-associated PLIN1 in CLSTN3B-deficient adipocytes^39^, together with recent evidence that SEIPIN facilitates PLIN1 recruitment in human adipocytes^46^, suggests that coordinated organization of ER-LD junctions by SEIPIN and CLSTN3B may be important for establishing and maintaining a protective LD protein coat. Given that SEIPIN can restrict the access of certain ER-derived proteins to nascent LDs^47^, it will be interesting to determine whether the organization of SEIPIN-containing junctions differs between nascent and mature LDs. Recent structural studies identifying an adipogenin (ADIG)-associated dodecameric SEIPIN complex provide a precedent for tissue-specific regulation of SEIPIN architecture^48^. The partial rescue of SEIPIN-deficient WAT by CLSTN3B overexpression further suggests that enhancing the “glue” function may only compensate for some, but not all, of the “staple” function. Thus, the coordination with mammalian adipocyte-enriched proteins such as CLSTN3B and ADIG may have allowed SEIPIN to acquire specialized functions beyond its evolutionarily conserved role in LD nucleation, thereby enabling adipocytes to expand and maintain LDs of extraordinary size.

Our findings further highlight an underappreciated distinction between CIDE recruitment to LD surfaces and its engagement in lipid transfer at LD-LD contacts. Previous studies established that CIDE proteins interact with anionic phospholipids^37^. In particular, CIDEA binds phosphatidylserine (PS) and other anionic phospholipids *in vitro*, while its interaction with phosphatidic acid (PA) has been implicated in promoting LD fusion^30^. Phosphatidylinositol 4-phosphate [PI(4)P] has also been identified as a regulator of CIDE recruitment^37^. Our observation that CLSTN3B deficiency disproportionately reduces LD-associated PS, accompanied by decreased CIDE abundance, suggests that anionic phospholipid enrichment contributes to the maturation of LD surface facilitating CIDE recruitment. However, the PTDSS1 KO cell phenotype revealed that reduced PS availability diminishes the broad association of CIDEA with LD surfaces while promoting its concentration at LD-LD contacts and enhancing CIDEA-dependent LD enlargement. These results suggest that phospholipid-dependent recruitment and activation of lipid transfer are distinct regulatory processes. One possibility is that PS-rich monolayers support an extensive pool of LD-associated CIDEA while limiting its redistribution into productive LD-LD junctions, thereby allowing LDs to acquire assimilation competence without initiating assimilation. The previous identification of an anionic phospholipid-binding polybasic motif that restrains CIDEC-mediated fusion provides precedent for inhibitory regulation through protein-lipid interactions, although the corresponding molecular mechanism has not been established for CIDEA^36^. Whether PS directly regulates the conformation or oligomerization of CIDEA, alters its spatial partitioning within the LD monolayer, or acts together with other phospholipid species remains unresolved. Defining how CIDE proteins transition from broad LD surface association to productive lipid-transfer assemblies represents an important direction for future investigation.

Why might restraining premature LD assimilation ultimately facilitate lipid consolidation? CIDE-mediated lipid transfer represents a facilitated form of Ostwald ripening in which differences in Laplace pressure between interconnected LDs provide a driving force for directional lipid transfer. Assuming comparable surface tensions, this driving force increases with the difference in LD curvature. The timing of assimilation relative to the development of size heterogeneity within the LD population may therefore have important consequences for the efficiency of subsequent consolidation. In CLSTN3B-deficient adipocytes, premature CIDE-mediated assimilation may rapidly deplete the population of small LDs before a subset of LDs has undergone sufficient expansion to become dominant lipid acceptors. The resulting accumulation of relatively homogeneous, intermediate-sized LDs may impose a kinetic bottleneck on further consolidation, as the reduced size disparity diminishes the driving force for directional lipid transfer (Figure 7). This effect may be compounded by the diminished abundance of LD-associated CIDE proteins resulting from defective surface maturation. Conversely, CLSTN3B may facilitate eventual consolidation by transiently preserving the population of small LDs while supporting the maturation and selective expansion of a subset of LDs, thereby establishing a highly polarized LD size distribution. Once a dominant LD emerges, the increasing size disparity between this LD and the surrounding smaller ones may further enhance directional lipid transfer, establishing a self-reinforcing process that ultimately favors monolocular lipid storage. Although the causal relationship between early LD size polarization and subsequent assimilation efficiency remains to be directly established, this model provides a biophysical explanation for the seemingly paradoxical observation that premature LD enlargement can compromise, rather than facilitate, eventual lipid consolidation.

Our findings thus provide a more precise framework for interpreting the role of CLSTN3B in LD size regulation. Qian et al. previously demonstrated that CLSTN3B associates with CIDE proteins and restricts their lipid-transfer activity, thereby promoting multilocularity in thermogenic adipocytes^38^. Our observations are consistent with an inhibitory effect of CLSTN3B on premature LD assimilation but reveal that such inhibition does not represent the ultimate functional outcome of CLSTN3B activity. Under conditions of diminished sympathetic input, CLSTN3B overexpression enhances rather than suppresses the transition toward monolocularity. Similarly, CLSTN3B promotes the emergence of exceptionally large LDs in cultured brown adipocytes and drives pronounced LD enlargement and monolocularity in SEIPIN-deficient BAT. These observations suggest that CLSTN3B regulates the timing and progression of lipid consolidation rather than imposing a general restriction on LD assimilation. During sustained sympathetic stimulation, SEIPIN-dependent LD replenishment, together with CLSTN3B-dependent restraint of premature assimilation, may favor the maintenance of multilocularity. Conversely, when sympathetic activity diminishes and LD replenishment subsides, CLSTN3B-dependent surface maturation and size polarization may facilitate the progressive consolidation of lipid stores into dominant LDs. This interpretation reconciles the apparent restriction of LD enlargement by CLSTN3B in thermogenically active brown adipocytes with its established role in promoting LD expansion and lipid storage in white adipocytes. More broadly, it illustrates how a common molecular machinery can generate markedly different organelle architectures by regulating the kinetics of an intrinsically favorable physical process in accordance with cellular metabolic demands.

Our findings also highlight the physiological importance of maintaining sufficient lipid reserves in BAT. CLSTN3B overexpression improved cold tolerance in SEIPIN-deficient mice despite the further loss of BAT multilocularity, suggesting that restoration of adipose lipid storage can improve thermogenic adaptation independently of the recovery of normal BAT architecture. Although intracellular BAT lipid stores and lipolysis are dispensable for cold tolerance under certain experimental conditions^49–52^, reliance on circulating substrates may impose constraints on the temporal organization of feeding and thermogenesis. Consistent with this notion, combined deletion of ATGL and HSL in brown adipocytes compromises cold tolerance under fasting but not fed conditions^52^, and chronic cold induces circadian oscillations in BAT lipogenesis that are important for maintaining body temperature during the resting phase^53^. The ability to replenish and securely store lipids may therefore provide a temporal buffer against fluctuations in nutrient availability. In this context, the coordinated regulation of LD replenishment and consolidation described here may serve not only to facilitate lipid mobilization during thermogenic activation but also to ensure the recovery and preservation of energy reserves, thereby supporting the temporal coordination of thermogenesis with the daily feeding-fasting cycle and the general circadian rhythm.

## Methods

### Mouse strains

All animal experiments were approved by the Institutional Animal Care and Use Committee (IACUC) of the University of Texas Southwestern Medical Center and conducted in accordance with institutional guidelines for animal care and use. Mice were euthanized by CO_2_ asphyxiation in accordance with IACUC-approved procedures and the recommendations of the American Veterinary Medical Association (AVMA). *Bscl2* floxed mice (*Bscl2^fl/fl^*) were kindly provided by Dr. Weiqin Chen (Medical College of Georgia, Augusta University) and have been described previously (Chen et al., 2012). To generate adipocyte-specific SEIPIN-deficient mice (Bscl2-KO), *Bscl2^fl/fl^* mice were crossed with transgenic mice expressing Cre recombinase under the control of the adiponectin promoter (*adq-cre*). The resulting *adq-cre*; *Bscl2^fl/fl^* mice were further crossed with *Clstn3b* transgenic mice to generate adipocyte-specific SEIPIN-deficient mice overexpressing CLSTN3B (*Bscl2-*KO*/Clstn3b-*Tg). The generation and characterization of the *Clstn3b* floxed and transgenic mouse lines have been described previously (Zhang et al., 2024, PMID: 39488519). Mice were maintained on a standard chow diet (PicoLab Rodent Diet 5L0D; approximately 13% of calories from fat, 57% from carbohydrates and 30% from protein). Unless otherwise indicated, mice were housed at 23°C under a 12-h light/12-h dark cycle and a relative humidity of 40-60%, with ad libitum access to food and water.

### Antibodies

The custom-generated rabbit polyclonal anti-CLSTN3B antibody was described previously (Zeng et al., 2019, PMID: 31043739). For direct immunofluorescence staining, the anti-CLSTN3B antibody was conjugated to Alexa Fluor 555 prior to use. Commercial primary antibodies included anti-PLIN1 (Abcam, ab3526; Cell Signaling Technology, 9349S), anti-FLAG (Sigma-Aldrich, F1804), anti-SEIPIN (ABclonal, A14583), anti-CIDEA (Proteintech, 13170-1-AP) and anti-βIII-tubulin (Abcam, ab52623). Fluorescent secondary antibodies included Alexa Fluor 568-conjugated goat anti-rabbit IgG (Invitrogen, A-11011).

### Quantification of LD-associated phospholipids

LDs were isolated from mouse brown adipose tissue (BAT) and subjected to proteinase K digestion as previously described (Zhang et al., 2024, PMID: 39488519). Briefly, BAT was minced and homogenized in HES buffer (20 mM HEPES, 1 mM EDTA and 250 mM sucrose). The homogenate was filtered through two layers of gauze and centrifuged at 2,000 × g for 5 min. The floating LD fraction was collected, washed twice in HES buffer, adjusted to 20% sucrose and overlaid sequentially with 5% sucrose in HE buffer and HE buffer (20 mM HEPES and 1 mM EDTA). LDs were recovered by flotation at 16,000 × g for 10 min at 4°C. For phospholipid analysis, isolated LDs were treated with proteinase K (1 mg/mL) for 5-15 min at 37°C, followed by addition of PMSF (1 mM) and flotation through a sucrose gradient at 210,000 × g for 1 h. Aliquots of the isolated LD suspensions (100-200 μL in HES buffer) were transferred to round-bottom glass tubes, and lipids were extracted using a previously described three-phase partitioning method with a mixture of 1 mL hexane, 1 mL methyl acetate, 0.75 mL acetonitrile, and 1 mL water. Samples were vortexed for 5 s and centrifuged at 2,671 × g for 5 min to achieve phase separation. The upper and middle phases were collected separately into glass tubes and dried under a stream of nitrogen. Phospholipids in the middle phase were quantified using the Phosphatidylcholine Assay Kit (Abcam, ab83377), Phosphatidylethanolamine Assay Kit (Abcam, ab241005; Sigma-Aldrich, MAK361), Phosphatidylserine Assay Kit (Sigma-Aldrich, MAK371) and Phosphatidylinositol Assay Kit (Abcam, ab252900) according to the respective manufacturers’ instructions. LD surface phospholipid density was estimated using the approach described previously (Zhang et al., 2024, PMID: 39488519). Total TAG content of each LD preparation was combined with image-derived measurements of mean individual LD volume and surface area to estimate the total LD surface area. Specifically, the estimated total LD core volume was divided by the mean individual LD volume to estimate LD number, and this estimate was multiplied by the mean individual LD surface area. The amount of each phospholipid class was normalized to the estimated total LD surface area of the corresponding preparation. For cell-based assays, relative LD surface PC density was determined using the same approach.

### Body temperature measurement and infrared thermography

For cold tolerance tests, mice were housed in a temperature-controlled environmental chamber maintained at 6°C. Core body temperature was measured using a microprobe thermometer (BAT-12, Physitemp Instruments) equipped with a rectal thermocouple probe (RET-3, Physitemp Instruments). Mice were gently restrained by hand, and the lubricated probe was inserted approximately 2 cm into the rectum. Temperature was recorded once a stable reading was obtained, typically within 10-15 s. Measurements were performed at matched times of day across experimental groups to minimize the influence of circadian variation. Infrared thermal images were acquired using a thermal imaging camera (TC004, TOPDON), and surface temperatures within the designated anatomical regions of interest were quantified from the thermal images.

### Glucose tolerance test

Twenty-week-old male mice maintained on a standard chow diet were fasted for 16 h with free access to water before the glucose tolerance test (GTT). Glucose was administered intraperitoneally at a dose of 1.5 g/kg body weight, and blood glucose levels were measured with a Contour Next EZ glucose monitor (Ascensia Diabetes Care, Parsippany, NJ 07054, United States) at 0, 15, 30, 60, 90, and 120 min.

### Lipid strip binding assay

The phospholipid-binding properties of CLSTN3B were examined using a lipid overlay assay with LipiDOT Strips™ membranes (Cayman Chemical, 38924). Membranes were first blocked in Tris-buffered saline (TBS) containing 3% fatty acid-free bovine serum albumin (BSA) for 12 h at 4°C to minimize nonspecific binding. Purified CLSTN3B protein (4 μg/mL), isolated from HEK293 cells expressing CLSTN3B as indicated, was diluted in blocking buffer and incubated with the lipid strips for 1 h at room temperature with gentle agitation. Following incubation, membranes were washed 5-6 times with wash buffer (≥10 mL per wash, 10 min each) at room temperature with gentle agitation. Membranes were then incubated with the appropriate primary antibody diluted in blocking buffer for 1 h at room temperature, followed by 5-6 washes as described above. Subsequently, membranes were incubated with the appropriate secondary antibody diluted in blocking buffer for 1 h at room temperature, washed 5-6 times, and bound protein was detected by chemiluminescence.

### Transmission electron microscopy

To examine the ultrastructural organization of ER-LD interfaces, SEIPIN-deficient SUM159 cells were transfected with CLSTN3B alone or together with SEIPIN. Cells expressing WT CLSTN3B or the CLSTN3B-CLSTN1 hybrid (C1) were also examined as indicated. Following transfection, cells were allowed to attach to MatTek glass bottom grid dishes (P35G-1.5-14-CGRD) and fixed with 4% paraformaldehyde + 0.1% glutaraldehyde in PBS containing 7.5% sucrose for 30 min at RT, blocked with 50 mM glycine for 15 min, permeabilized with 0.25% saponin for 30 min. Cells were than incubated with the CLSTN3B or FLAG antibody at 4°C overnight and then with the fluoronanogold secondary antibody (Nanoprobes 7403-1) for 2 h at RT. Images for taken on a Zeiss 900 confocal microscope to identify the coordinates of the cells for EM analysis. The cells were further gold-enhanced for 2.5 min using a gold enhancement kit (Nanoprobes). After washing with water and 0.1M cacodylate buffer, samples were fixed with 1% OsO4 and 0.8% potassium ferricyanide in 0.1M cacodylate buffer for 1h, stained en bloc with 2% aqueous uranyl acetate, dehydrated with increasing concentration of ethanol, and embedded in Epon. Blocks were sectioned with a diamond knife (Diatome) on a Leica Ultracut 7 ultramicrotome (Leica Microsystems) and collected onto copper grids. Images were acquired on a JOEL 1400 Plus transmission electron microscope equipped with a LaB6 source using a voltage of 120 kV, and the images were captured by an AMT BIOSPRINT 16M-ActiveVu mid mound CCD camera.

### Hematoxylin and eosin (H&E) staining

Tissue samples were fixed in buffered formalin (Fisherbrand, #245-685) for 12 h at 4°C with gentle agitation, followed by incubation in 70% ethanol for an additional 24 h at 4°C with gentle agitation. Paraffin embedding, sectioning at a thickness of 4 μm, and hematoxylin and eosin (H&E) staining were performed by the Tissue Management Shared Resource at the University of Texas Southwestern Medical Center.

### Surgical denervation of brown adipose tissue

Mice were anesthetized with isoflurane, and an incision was made in the interscapular region to expose the underlying BAT. Nerve bundles innervating the interscapular BAT were carefully identified and transected under a dissecting microscope, with particular care taken to preserve the blood vessels supplying the tissue. Sham-operated mice underwent the same surgical procedure without nerve transection. Following surgery, the incision was closed, and mice were allowed to recover for 2 weeks before tissue collection. The efficacy of denervation was assessed by measuring norepinephrine (NE) content in BAT using high-performance liquid chromatography coupled with electrochemical detection (HPLC-ECD) and by immunofluorescence staining for βIII-tubulin.

### βIII-tubulin immunofluorescence staining of BAT

Immunofluorescence staining of BAT was performed as previously described (Zeng et al., 2019, PMID: 31043739). Freshly dissected BAT was fixed overnight in 4% paraformaldehyde, cryoprotected in 30% sucrose, and embedded in Tissue-Tek O.C.T. Compound (Sakura Finetek, 4583). Cryosections (30 μm) were permeabilized and blocked overnight in PBS containing 0.3% Triton X-100 and 5% fetal bovine serum (FBS). Sections were incubated for 48 h with a rabbit monoclonal antibody against βIII-tubulin (Abcam, ab52623, 1:200), followed by extensive washing and incubation with an Alexa Fluor-conjugated anti-rabbit secondary antibody for 48 h. After washing, sections were mounted in ProLong Diamond Antifade Mountant (Thermo Fisher Scientific, P36965) and imaged using confocal microscopy.

### Quantification of norepinephrine by HPLC-ECD

Norepinephrine (NE) content in BAT was measured by high-performance liquid chromatography coupled with electrochemical detection (HPLC-ECD). Each BAT lobe was homogenized in 500 μL of ice-cold 1 M perchloric acid using a TissueLyser at 25 Hz for 7.5 min. Homogenates were centrifuged at 20,000 × g for 5 min, and 100 μL of the resulting supernatant was mixed with 45 μL of 2 M KOH/MOPS solution to partially neutralize the acid while maintaining an acidic pH. Precipitated potassium perchlorate was removed by centrifugation at 20,000 × g for 2 min. Chromatographic separation was performed using an Agilent 1260 Infinity II HPLC system equipped with an ACQUITY UPLC BEH C18 column (Waters) and coupled to a DECADE Elite electrochemical detector fitted with a SenCell flow cell containing a 2-mm glassy carbon working electrode and an *in situ* Ag/AgCl (ISAAC) reference electrode (Antec Scientific). The mobile phase consisted of 100 mM acetic acid, 20 mM citric acid, 0.2 mM EDTA, 7.5% (v/v) methanol, 2 mM NaCl and 500 mg/L sodium octanesulfonate, adjusted to pH 4.86 with NaOH. The flow rate was 0.085 mL/min, the column temperature was maintained at 35°C, and the injection volume was 5 μL. NE was detected at a working electrode potential of +0.5 V relative to the ISAAC reference electrode. Chromatograms were acquired using Agilent OpenLab CDS software, and absolute NE amounts were quantified by peak area integration and calibration against an authentic NE standard. Equivalent fractions of the extract from each BAT lobe were analyzed without normalization to tissue mass.

### Body composition analysis

Whole-body fat mass and lean mass were measured by quantitative magnetic resonance using a body composition analyzer (EchoMRI-100, EchoMRI LLC, Houston, TX, USA). Measurements were performed in conscious mice without anesthesia. Fat mass and lean mass were expressed as percentages of total body weight.

### Isolation and culture of mature primary brown adipocytes and time course norepinephrine stimulation

Mature primary brown adipocytes were isolated and cultured as previously described (Zeng et al., 2019, PMID: 31043739; Zhang et al., 2024, PMID: 39488519). Briefly, interscapular BAT was dissected, finely minced and digested for 30 min at 37°C in digestion buffer consisting of Hanks’ balanced salt solution (HBSS) supplemented with 4% fatty acid-free BSA, 2 mg/mL collagenase B (Worthington Biochemical, LS004147), 1 mg/mL soybean trypsin inhibitor (Worthington Biochemical, LS003587), and 25U/mL Benzonase (Sigma, 71206-3). Following centrifugation at 30 × g for 10 min, the buoyant mature adipocytes were collected and washed three times with DMEM supplemented with 10% fetal bovine serum (FBS). Adipocytes were transferred to 48-well plates filled with culture medium and covered with glass coverslips precoated with poly-D-lysine and laminin. After overnight incubation at 37°C, the coverslips were inverted and transferred to fresh culture medium. To examine the dynamics of LD remodeling, primary brown adipocytes were stimulated overnight with 1 μM norepinephrine (NE; Sigma-Aldrich, A9512). Following NE stimulation, cells were washed and maintained in NE-free culture medium supplemented with 20 nM insulin. Cells were fixed before NE stimulation, immediately after NE withdrawal (day 0), and on days 1, 3 and 5 after NE withdrawal. LDs were stained with BODIPY and imaged by confocal microscopy. Three-dimensional reconstruction and quantitative analysis of confocal z-stack images were performed to determine LD number, size and volume distributions.

### CRISPR-Cas9-mediated depletion of CIDEA and CIDEC in SVF-derived brown adipocytes

CIDEA and CIDEC were targeted simultaneously in brown adipocytes using a plasmid-based CRISPR-Cas9 system. Two guide RNAs (gRNAs) targeting each of the mouse *Cidea* and *Cidec* genes were cloned into pX333-based vectors. An additional SpCas9 expression plasmid (pAAV-EFS-SpCas9; Addgene, #104588) was included to enhance Cas9 expression. Stromal vascular fraction (SVF) cells isolated from interscapular BAT of WT and *Clstn3b*⁻/⁻ mice were cultured in DMEM supplemented with 10% fetal bovine serum (FBS) and 1% penicillin/streptomycin. SVF cells were co-transfected with the indicated gRNA and Cas9 expression plasmids using CombiMag (OZ Biosciences, CM20200) in combination with HighGene transfection reagent (ABclonal, RM09014). Following transfection, confluent SVF cells were induced to undergo adipogenic differentiation using a protocol adapted from our previous study (Zhang et al., 2024, PMID: 39488519). Briefly, cells were incubated for 48 h in DMEM supplemented with 10% FBS, 1% penicillin/streptomycin, 20 nM insulin, 1 μM dexamethasone, 0.5 mM 3-isobutyl-1-methylxanthine (IBMX), 1 μM rosiglitazone and 1 nM triiodothyronine (T3). Cells were subsequently maintained in DMEM supplemented with 10% FBS, 1% penicillin/streptomycin, 20 nM insulin and 1 μM rosiglitazone, with medium replacement every two days until differentiation was complete. Differentiated adipocytes expressing the mCherry transfection reporter were identified by fluorescence microscopy and analyzed alongside neighboring mCherry-negative adipocytes within the same cultures. LD morphology and size distributions were assessed by three-dimensional reconstruction and quantitative analysis of confocal z-stack images. The gRNA sequences used in this study were as follows (5 ′ to 3 ′): *Cidea* gRNA1, GAGACCGCCAGGGACTACGC; *Cidea* gRNA2, GCGAGCTGGATGTATGAGGG; *Cidec* gRNA1, GACAGCGACCTGGGGTACAGG; and *Cidec* gRNA2, GTCTGCGGTGCTAACACGACA.

### Endogenous complex co-immunoprecipitation

Endogenous CLSTN3B-SEIPIN complexes were isolated from mouse BAT using a microsomal fractionation and immunoprecipitation procedure adapted from our previous study (Zhang et al., 2024, PMID: 39488519). Briefly, BAT from WT mice was homogenized in HES buffer (20 mM HEPES, 1 mM EDTA and 250 mM sucrose, pH 7.4) supplemented with a protease inhibitor cocktail. The homogenate was filtered through two layers of cheesecloth and centrifuged at 16,000 × g for 15 min. After removal of the floating lipid layer, the supernatant was collected and subjected to ultracentrifugation at 210,000 × g for 70 min to isolate the microsomal fraction. Microsomal pellets were solubilized in immunoprecipitation buffer (25 mM HEPES, 150 mM NaCl, 1 mM EDTA, 1% n-dodecyl-β-D-maltoside (DDM), pH 7.4) supplemented with a protease inhibitor cocktail. Solubilized microsomal proteins were incubated with Dynabeads Protein G preloaded with either a custom-generated rabbit anti-CLSTN3B antibody or nonspecific IgG for 2 h at 4°C. The beads were washed three times with immunoprecipitation buffer for 5 min each, and bound protein complexes were competitively eluted with 100 μg/mL CLSTN3B antigenic peptide for 30 min at room temperature. The immunoprecipitates and corresponding input samples were resolved by SDS-PAGE and subjected to immunoblotting with antibodies against CLSTN3B and SEIPIN or directly subjected MS analysis.

### Co-immunoprecipitation and domain mapping of the CLSTN3B-SEIPIN interaction

To map the regions of CLSTN3B that contribute to its association with SEIPIN, a series of FLAG-tagged CLSTN3B constructs were generated, including full-length CLSTN3B (residues 1– 357), the N-terminal LD-targeting fragment (residues 1-198) fused to mCherry, the C-terminal fragment (residues 199–357), and three truncation mutants containing the transmembrane domain and progressively longer portions of the ER luminal domain (residues 247-283, 247-328, and 247-357). HEK293 cells were co-transfected with plasmids encoding SEIPIN and the indicated FLAG-tagged CLSTN3B constructs. Cells were harvested and lysed in a buffer containing 25 mM Tris-HCl (pH 8.0), 150 mM NaCl and 1% (w/v) n-dodecyl-β-D-maltoside (DDM), supplemented with a protease inhibitor cocktail. The clarified cell lysates were incubated with anti-FLAG affinity beads for 2 h at 4°C. Following washing, bound protein complexes were competitively eluted with 3×FLAG peptide (Sigma-Aldrich, F4799). The eluted proteins were separated by SDS-PAGE and subjected to immunoblotting with anti-SEIPIN and anti-FLAG antibodies to assess the association of SEIPIN with individual CLSTN3B fragments and the recovery.

### Semi-reconstituted ER-to-LD phospholipid transfer assay

ER-to-LD phospholipid transfer was assessed using a semi-reconstituted system adapted from our previously described method (Zhang et al., 2024, PMID: 39488519). SEIPIN-deficient SUM159 cells were transfected with CLSTN3B alone or together with SEIPIN. At 24 h after transfection, cells were incubated with 100 μM propargyl-choline for 24 h to metabolically label newly synthesized phosphatidylcholine (Alk-PC). Cells were washed with PBS, harvested and mechanically disrupted by passage through a 27-gauge needle. Cell lysates were centrifuged at 1,000 × g for 10 min to remove nuclei and cellular debris. Microsomes were subsequently isolated by sucrose-gradient ultracentrifugation at 210,000 × g for 1 h and resuspended in assay buffer containing 25 mM HEPES, 150 mM NaCl, 10 mM MgCl_2_, 1 mM CaCl_2_, 1 mM ATP and 0.5 mM GTP. Recipient LDs were isolated from the BAT of *Clstn3b*⁻/⁻ mice as described above. The isolated LDs were mixed with the Alk-PC-labeled microsomes and incubated for 12 h or overnight at room temperature. Following centrifugation at 100 × g for 5 min, the buoyant LD fraction was recovered and treated with 1 mg/mL proteinase K for 5 min to detach associated microsomal membranes. Proteolysis was terminated by treatment with 1 mM PMSF for 5 min, followed by flotation of LDs at 100 × g for 5 min. Microsome-derived Alk-PC retained on the recipient LDs was visualized by copper-catalyzed azide-alkyne cycloaddition using 50 μM CalFluor 647 azide, a BTTAA-CuSO_4_ complex and 2.5 mM sodium ascorbate for 1 h at room temperature. LDs were counterstained with BODIPY Neutral Lipid Stain (1:200) for 15 min and imaged using a ZEISS LSM 900 confocal microscope. LD-associated Alk-PC fluorescence was quantified as a readout of donor-derived PC retained on pre-existing recipient LDs. The distribution of LD-associated fluorescence was analyzed after log₂ transformation.

### Measurement of hepatic glycogen content

Hepatic glycogen content was determined using a modified phenol-sulfuric acid method as previously described (Schaubroeck et al., 2022, PMID: 35179318). Briefly, frozen liver tissues were pulverized under liquid nitrogen, and approximately 20-30 mg of tissue was digested in 200 μL of 0.5 M NaOH at 100°C for 30 min with intermittent mixing. After cooling to room temperature, 50 μL of 9.5% (w/v) sodium sulfate and 600 μL of absolute ethanol were added to precipitate glycogen. Samples were centrifuged at 2,000 × g for 10 min, and the resulting pellets were air-dried for 5-10 min and dissolved in 1 mL of deionized water by vortexing. Insoluble debris was removed by centrifugation at 2,000 × g for 5 min at room temperature. For colorimetric quantification, 5 μL of the resulting supernatant was diluted with 45 μL of deionized water, followed by the sequential addition of 300 μL of concentrated sulfuric acid (95-98%) and 45 μL of 5% (w/v) phenol. After incubation at room temperature for 30 min, 280 μL of each reaction mixture was transferred to a 96-well plate, and absorbance was measured at 488 nm using a microplate reader. Glycogen content was calculated against a standard curve generated using purified bovine liver glycogen (Sigma-Aldrich, G0885) and expressed as milligrams of glycogen per gram of wet liver tissue. All samples were assayed in technical duplicate.

### Measurement of hepatic triacylglycerol content

Hepatic triacylglycerol (TAG) content was measured using a Triglyceride Colorimetric Assay Kit (Cayman Chemical, 10010303) following the manufacturer’s protocol with modifications. Briefly, liver tissues were weighed and homogenized in NP-40 Substitute Assay Reagent (1×). The homogenates were centrifuged at 10,000 × g for 10 min at 4°C, and the supernatants, including the upper lipid layer, were collected and diluted as appropriate. Aliquots (10 μL) of the diluted samples were incubated with 150 μL of the enzyme reagent for 60 min at room temperature, and absorbance was measured at 540 nm. TAG concentrations were determined using a standard curve generated with the TAG standard provided with the kit. All samples were assayed in technical duplicate, and TAG content was expressed as milligrams of TAG per gram of wet liver tissue.

### Phosphatidylserine supplementation and CIDEA expression in CHO cells

Phosphatidylserine (PS) vesicles were prepared using 1-palmitoyl-2-oleoyl-sn-glycero-3-phospho-L-serine (16:0/18:1 PS, POPS). Briefly, PS dissolved in chloroform was dried under a stream of nitrogen and subsequently desiccated under vacuum overnight to remove residual solvent. The dried lipid film was hydrated in PBS to a final concentration of 5 mM. The lipid suspension was subjected to five freeze-thaw cycles, followed by 11 passages through a polycarbonate membrane with a pore size of 1.0 μm. The resulting PS vesicle suspension was stored at 4°C for up to three weeks and passed through the extrusion membrane once more immediately before use. Parental CHO-K1 cells and *Ptdss1*⁻/⁻ CHO-K1 cells were transfected with a plasmid encoding FLAG-tagged CIDEA (CIDEA-FLAG), and LD formation was induced by 12 hours of 100 uM oleic acid supplementation. For PS supplementation experiments, *Ptdss*1⁻/⁻ cells were treated with PS vesicles at a final concentration of 50 μM before CIDEA transfection. PS supplementation was maintained throughout transfection and the subsequent culture period until cell fixation. *Ptdss1*⁻/⁻ cells cultured under otherwise identical conditions without PS supplementation served as controls. Parental CHO-K1 cells were maintained without PS supplementation. Cells were fixed and immunostained with an anti-FLAG antibody to visualize CIDEA, and LDs were counterstained with LipidTOX 647. Confocal z-stack images were acquired and subjected to three-dimensional reconstruction and quantitative analysis to determine LD size distributions, surface-area-normalized CIDEA fluorescence intensity, relative CIDEA surface coverage, CIDEA enrichment at LD-LD interfaces, and the spatial distribution of CIDEA-positive domains on individual LD surfaces.

### Tandem affinity purification and size-exclusion chromatography of the SEIPIN-CLSTN3B-C complex

Strep-tagged SEIPIN and the FLAG-tagged C-terminal fragment of CLSTN3B (CLSTN3B-C) were co-expressed in HEK293F suspension cells. Following protein expression, cells were harvested by centrifugation and resuspended in lysis buffer supplemented with a protease inhibitor cocktail. Membrane proteins were solubilized with 1% (w/v) n-dodecyl-β-D-maltoside (DDM) at 4°C for 2 h. Following centrifugation to remove insoluble material, the clarified lysate was subjected to tandem affinity purification. Briefly, the lysate was incubated with anti-FLAG affinity resin (GenScript) at 4°C for 1 h. After extensive washing, bound proteins were competitively eluted with 0.2 mg/mL FLAG peptide. The eluate was subsequently incubated with Strep-Tactin affinity resin (IBA Lifesciences, 2-5030-025) at 4°C for 1 h. Following washing, the protein complex was eluted with 1x buffer BXT (IBA Lifesciences, 2-1042-025). The affinity-purified protein complex was concentrated and further purified by size-exclusion chromatography using a Superose 6 10/300 GL column (GE Healthcare). Fractions collected across the elution profile were resolved by SDS–PAGE and visualized by Coomassie blue staining to assess the co-elution of SEIPIN and CLSTN3B-C.

### Quantitative analysis of adipose tissue histology

Quantitative analysis of LD morphology in BAT and WAT was performed on HE histology sections using custom Python-based image analysis pipelines. Images were spatially calibrated using the corresponding microscopy metadata. Individual LD profiles were identified based on their characteristic low staining intensity relative to surrounding cellular structures. Image segmentation incorporated intensity-based foreground identification, morphological processing and separation of adjacent LD profiles. Segmentation outputs were visually inspected to identify inappropriate merging or subdivision of LD profiles and erroneous segmentation of non-LD structures, including vascular lumina and tissue-processing artifacts.

The cross-sectional area of each segmented LD profile was calculated from its pixel count and the calibrated pixel dimensions. Equivalent circular diameter was calculated as 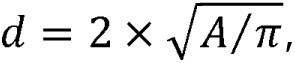 where A represents the cross-sectional area of the LD profile. LD number density was calculated by normalizing the number of segmented LD profiles to the analyzed tissue area. The fraction of tissue area occupied by LDs was calculated by dividing the summed area of segmented LD profiles by the analyzed tissue area.

To distinguish changes in the numerical representation of differently sized LDs from changes in the partitioning of stored lipids, both number-weighted and area-weighted LD size distributions were generated. For area-weighted distributions, each LD profile was weighted according to its cross-sectional area. Area-weighted cumulative distributions were calculated by ranking individual LD profiles by size and expressing their cumulative area as a fraction of the total segmented LD area. Median and 90th-percentile LD sizes were calculated from the corresponding size distributions. Measurements derived from histological sections represent two-dimensional LD profiles rather than reconstructed three-dimensional LD volumes.

Multiple representative histological fields were acquired from five mice per genotype to capture both intra-animal morphological heterogeneity and inter-animal biological variability. LD morphological parameters were quantified independently for each imaging field.

### Three-dimensional LD segmentation and population analysis

Three-dimensional fluorescence image stacks were analyzed using custom Python pipelines incorporating NumPy, SciPy, scikit-image and tifffile. Spatial calibration was obtained from the original image metadata or calibrated TIFF stacks, and the anisotropic voxel dimensions were explicitly incorporated into distance, volume and surface area calculations.

Individual LDs were segmented from the neutral lipid fluorescence channel. Following Gaussian smoothing, foreground voxels were identified by intensity thresholding and separated into individual LDs using marker-controlled three-dimensional watershed segmentation. Segmentation parameters were adapted to accommodate differences in LD size, packing density and image characteristics among experimental systems. In densely populated cells, additional constraints based on LD geometry and local intensity minima between adjacent LDs were used to distinguish closely apposed droplets while minimizing inappropriate subdivision of individual LDs. Segmentation masks were inspected in individual optical sections and orthogonal projections, and manual splitting or merging of incorrectly segmented objects was performed where necessary.

LD volume was calculated by multiplying the number of voxels assigned to each LD by the calibrated voxel volume. The equivalent spherical diameter of each LD was calculated as 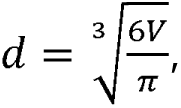, where (V) is the measured LD volume. Triangulated LD surfaces were reconstructed from individual segmentation masks using the marching cubes algorithm, and surface areas were calculated by summing the areas of individual surface triangles. Reconstructed surfaces were exported in VTK PolyData format for three-dimensional visualization.

LDs intersecting the boundaries of the acquired image stack were identified and annotated. For analyses of LD population size and size distribution, boundary-intersecting LDs were retained because their exclusion would preferentially remove larger LDs and introduce a systematic bias toward smaller droplets. Their volumes were calculated from the segmented portions present within the acquired imaging volume without extrapolation of missing portions.

For analysis of LD population remodeling following NE stimulation and withdrawal, individual adipocytes were analyzed separately. A total of 114,069 LDs from 502 adipocytes representing five genotypes and five time points were included. LD number was calculated for each adipocyte, and LDs were categorized according to their equivalent spherical diameters as small (<2 µm), intermediate-sized (2-10 µm) or large (≥10 µm).

Number-weighted and volume-weighted LD diameter distributions were calculated independently for each adipocyte. Equivalent LD diameters were assigned to 140 logarithmically spaced bins spanning 0.12-50 µm. For number-weighted distributions, each LD contributed equally to its corresponding bin, whereas for volume-weighted distributions, each LD contributed according to its measured volume. The resulting distributions were smoothed using a Gaussian kernel with a standard deviation of 2.5 bins and reflective boundary conditions, and normalized to unit integral over the log_10_-transformed diameter axis. Cell-specific distributions were subsequently averaged with equal weighting of individual adipocytes. Variability across adipocytes was expressed as the standard error of the mean (s.e.m.).

The percentage of total cellular LD volume contributed by LDs exceeding a specified diameter threshold was calculated for each adipocyte as 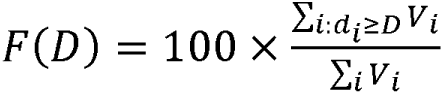 where (D) represents the selected equivalent diameter threshold and (V_i_) represents the measured volume of individual LDs. Thresholds of 2, 5 and 10 µm were used for analyses at day 0, day 1 and days 3 and 5 following NE withdrawal, respectively.

Representative three-dimensional reconstructions were selected based on their LD number and size distributions and visualized using VTK with orthographic projection. Individual LDs were color-coded according to their measured equivalent diameters, with blue, yellow and magenta representing small, intermediate-sized and large LDs, respectively. Reconstructions presented together in the NE time-course montage were displayed at identical physical magnification.

For analysis of LD morphology in untransfected CHO cells, individual cells were manually delineated in ImageJ and exported as calibrated fluorescence TIFF stacks. A uniform intensity threshold of 1,100 was applied to identify LD foreground voxels across genotypes. Objects smaller than 20 voxels were removed, and touching LDs were separated by intensity-guided watershed segmentation using local maxima with a minimum intensity prominence of 800 and a minimum physical separation of 0.24 µm.

To further resolve densely clustered LDs, selected objects were fitted using competing single- and double-ellipsoid fluorescence intensity models. Axially elongated ellipsoids were used to accommodate the anisotropic optical resolution of the image stacks. Additional subdivision was accepted only when the double-ellipsoid model substantially improved the fit and the resulting daughter objects satisfied minimum size, separation, connectivity and fluorescence intensity criteria. A minimum improvement in fitting error of 30% was required for complete objects and 38% for boundary-intersecting objects. This refinement was restricted to the originally segmented foreground and therefore did not increase the total segmented LD volume.

For comparisons between untransfected and CIDEA-expressing CHO cells, individual imaging regions were used as the units of analysis. For selected regions containing multiple cells, LD number per cell was calculated by dividing the total number of segmented LDs by the manually determined number of cells within the region. Mean individual LD volume was calculated by dividing the total measured LD volume by the number of LDs in each region. Each imaging region contributed one observation to the statistical comparison, irrespective of the number of cells contained within that region.

### Quantification of SEIPIN assemblies associated with individual LDs

The spatial organization of endogenous SEIPIN assemblies was analyzed in fluorescence image stacks acquired from cells expressing GFP-tagged endogenous SEIPIN. Individual LDs were segmented and reconstructed from the neutral lipid fluorescence channel independently of the SEIPIN-GFP signal.

SEIPIN-GFP puncta were identified in three dimensions based on fluorescence intensity and local signal contrast. Local background correction and spatial separation criteria were applied to distinguish discrete SEIPIN assemblies from diffuse fluorescence and adjacent puncta. The physical coordinates of individual puncta were subsequently mapped onto the reconstructed LD population.

To assign SEIPIN puncta to individual LDs, a nearest-surface ownership algorithm was implemented. For each detected punctum, distances to the surfaces of neighboring LDs were calculated using calibrated three-dimensional coordinates. Puncta were assigned to their closest LD surface subject to proximity and assignment criteria designed to minimize ambiguous association with closely apposed LDs. Each punctum was assigned to at most one LD, thereby preventing the repeated counting of individual SEIPIN assemblies.

The number of SEIPIN puncta associated with each LD was determined, and LDs were classified according to their associated puncta number. The proportions of LDs associated with multiple SEIPIN puncta were quantified across the LD population and independently for each imaging field.

To examine the relationship between LD size and SEIPIN association, the number of LD-associated SEIPIN puncta was modeled as a power-law function of LD surface area: N = kA^α^ where (N) represents the number of SEIPIN puncta associated with an LD, (A) represents its surface area, (k) is a scaling coefficient and α is the scaling exponent. Differences in scaling behavior between control and CLSTN3B-expressing cells were assessed using the interaction between experimental condition and LD surface area in the corresponding regression model.

### Quantification of CLSTN3B and CIDEA organization on LD surfaces

To quantitatively characterize the three-dimensional organization of LD-associated proteins, we developed a surface-based fluorescence analysis pipeline in which protein fluorescence signals were mapped onto triangulated surfaces reconstructed from independently segmented LDs. For quantification of CLSTN3B surface coverage, individual LDs were segmented from the neutral lipid fluorescence channel using intensity thresholding and marker-controlled watershed segmentation. To minimize erroneous segmentation of diffuse fluorescence and incomplete LD profiles near the upper and lower boundaries of the imaging stack, axial boundary restrictions and geometric filtering were applied. In the stringent segmentation pipeline, an LD-channel intensity threshold of 1,000 was used, and candidate LDs with centroids located within 0.9 µm of either terminal Z plane were excluded. Additional geometric criteria were applied to peripheral objects to eliminate thin or irregular fluorescence structures inconsistent with LD morphology.

Individual LD surfaces were reconstructed as triangular meshes. Local outward-facing surface normals were calculated, and CLSTN3B fluorescence was sampled along each normal using trilinear interpolation. Fluorescence was sampled from 0.05 µm inside to 0.10 µm outside the reconstructed LD surface at nominal intervals of 0.025 µm. Sampling was terminated upon encountering a neighboring segmented LD or the boundary of the acquired imaging volume, thereby minimizing inappropriate assignment of neighboring fluorescence signals.

The maximum fluorescence intensity along each local sampling trajectory was used to determine whether the corresponding surface element was associated with CLSTN3B. A uniform fluorescence intensity threshold of 400 was applied to classify individual surface elements. CLSTN3B surface coverage was calculated as the percentage of the total reconstructed LD surface area classified as CLSTN3B-positive: 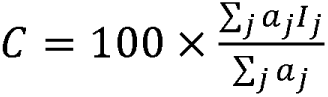 where (a_j_) is the area of an individual surface triangle and (I_j_) is a binary variable indicating whether the corresponding fluorescence signal exceeds the threshold.

Spatial continuity of CLSTN3B coverage was assessed by identifying connected components of adjacent CLSTN3B-positive surface triangles sharing common edges. The area of the largest connected CLSTN3B-positive domain was expressed as a percentage of the total LD surface area. Coverage distributions were generated using Gaussian kernel density estimation with reflective boundary correction at 0% and 100% coverage. Individual imaging-field distributions were normalized and averaged with equal weighting.

For analysis of CIDEA organization on LD surfaces in CHO cells, individual imaging regions containing CIDEA-expressing cells were manually selected. LDs were segmented using intensity-based foreground identification and geometric refinement designed to separate adjacent LDs within densely clustered populations. Triangulated LD surfaces were subsequently generated and used for quantitative mapping of CIDEA fluorescence.

CIDEA fluorescence was sampled along the local surface normals of individual LDs. The local background fluorescence was estimated from regions outside the segmented LD population, and background variability was estimated using the median absolute deviation. Background-subtracted CIDEA fluorescence signals were integrated over the reconstructed LD surface. Surface-area-normalized fluorescence was calculated by dividing the integrated CIDEA signal by the corresponding LD surface area. For imaging-field comparisons, integrated fluorescence and surface areas of the relevant LD population were summed before normalization.

To distinguish changes in the spatial organization of CIDEA from changes in its overall abundance, relative surface coverage was calculated using an LD-specific fluorescence threshold. For each LD, the area-weighted 95th percentile of background-subtracted surface fluorescence was determined. Surface triangles exhibiting fluorescence intensities greater than or equal to 50% of this value were classified as CIDEA-positive. Relative CIDEA surface coverage was calculated as the fraction of LD surface area occupied by these positive triangles. LDs with a 95th-percentile surface signal-to-background-noise ratio below 6 were excluded from relative spatial-pattern analyses.

To quantify preferential CIDEA localization at LD-LD interfaces, individual LD surface triangles were classified according to their distance from neighboring segmented LDs. Surface regions within 0.35 µm of a neighboring LD were designated LD-LD interface-associated regions. CIDEA junctional enrichment was calculated as the ratio of mean background-subtracted CIDEA fluorescence intensity at interface-associated regions to that at the remaining LD surface. LDs exhibiting greater than twofold enrichment were classified as strongly junction-enriched. LDs lacking evaluable interface-associated or non-interface-associated surface regions were excluded from this calculation.

To characterize the size distribution of individual CIDEA-positive surface domains, adjacent positive surface triangles sharing common edges were grouped into connected components. Domains with a surface area below 0.04 µm² were excluded from patch-size analysis. The area of each retained domain was expressed as a percentage of the total surface area of its corresponding LD. Density distributions of individual domain coverage were calculated using a common Gaussian smoothing bandwidth, and field-specific distributions were averaged with equal weighting of imaging fields. Area-weighted patch distributions were additionally calculated by weighting individual domains according to their measured surface areas.

All fluorescence-based measures of LD surface association and LD-LD interfaces represent spatial proximity at the resolution of the acquired images rather than direct measurements of molecular binding or membrane contact.

## Statistical analysis

Statistical analyses and graphical presentation were performed using R and Python. Quantitative data are presented as mean ± s.e.m., unless otherwise indicated. For image-based analyses, measurements were aggregated at the level of individual adipocytes or imaging fields where appropriate. For LD population analyses, size distributions were normalized independently for each adipocyte or imaging field before averaging, thereby preventing samples containing disproportionately large numbers of LDs from dominating the population-level distributions.

Statistical comparisons between two groups were performed using two-sided Student’s t-tests, Welch’s t-tests or Mann-Whitney U-tests, as appropriate. Comparisons among multiple groups were performed using one-way analysis of variance (ANOVA) followed by Tukey’s multiple-comparison test or pairwise statistical tests with Holm correction for multiple comparisons. For time-course experiments involving comparisons among genotypes at individual time points, multiple-comparison correction was applied separately within each time point. Differences in the scaling relationship between LD surface area and LD-associated SEIPIN puncta number were assessed using the interaction term between experimental condition and LD surface area in the corresponding regression model.

The statistical tests, sample sizes, units of analysis and measures of variability are specified in the corresponding figure legends. P values below 0.05 were considered statistically significant.

## Acknowledgement

We thank Robert V. Farese, Jr., Tobias C. Walther, and Jeeyun Chung for generously providing the SEIPIN-deficient SUM159 cells and the cell line harboring GFP-tagged endogenous SEIPIN; Weiqin Chen for generously providing the *Bscl2* floxed mice; Michael S. Brown, Joseph L. Goldstein, and Xiaochun Li for generously sharing the *Ptdss1*-/- CHO-K1 cell line. We thank Dr. Andrew Lemoff and the Proteomics core at UTSW for the proteomics analysis; the Molecular Pathology core at UTSW for the histology analysis; the EM core at UTSW (supported by NIH grant 1S10OD021685-01A1) for project discussion and EM sample preparation. X.Z. is a Rita C. and William P. Clements, Jr. Scholar in Biomedical Research. This study was supported by the Endowed Scholars in Medical Science Program at UTSW, Cancer Prevention and Research Institute of Texas grant RR200084 and RP250463, NIH R01DK135556, Welch Foundation Award I-2220-20240404, and American Heart Association Award 23CDA1050474 to X.Z.

## Author contributions

C.Z. and X.Z conceived the project. C.Z. and X.Z. designed the experiments. C.Z., D.Y., M.B., M.L., and X.Z. performed the bulk of the experiments. B.L. performed SEIPIN-CLSTN3B-C complex analysis. M.Y. performed some imaging analyses. X.Z. and C.Z. wrote the manuscript. All authors participated in reviewing and discussing the manuscript.

## Competing interests

The authors declare no competing interests.

---

**Figure S1.**
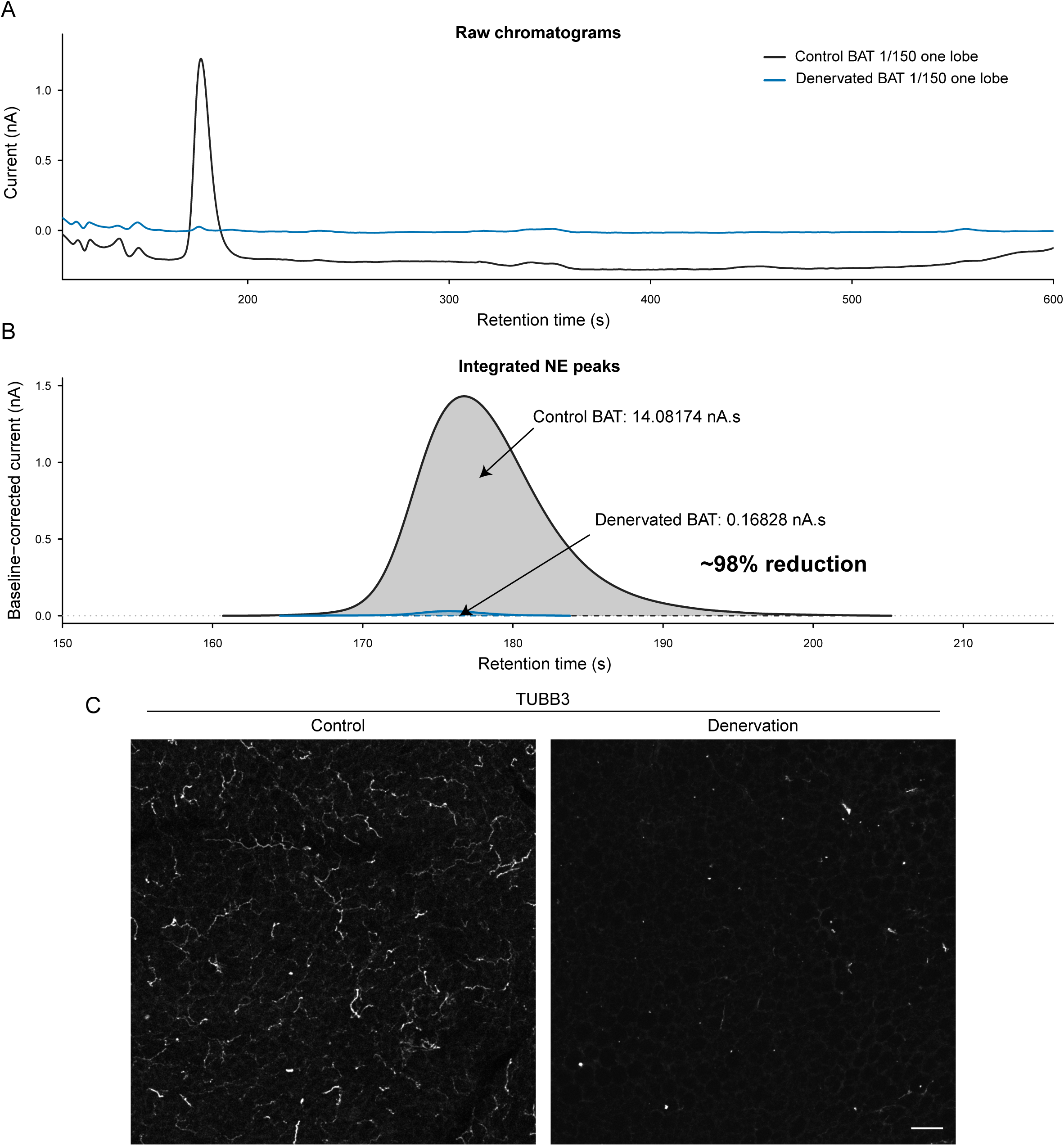
Validation of surgical denervation of brown adipose tissue. (A) Representative HPLC chromatograms with electrochemical detection of norepinephrine (NE) in control and surgically denervated BAT. Each sample represents 1/150 of a BAT lobe. (B) Baseline-corrected NE peaks and corresponding integrated peak areas, showing a greater than 98% reduction in NE content following denervation. (C) Representative immunofluorescence images of βIII-tubulin (TUBB3), a neuronal marker, in control and denervated BAT, showing a marked depletion of nerve fibers following surgical denervation. Scale bar, 50 μm.

**Figure S2.**
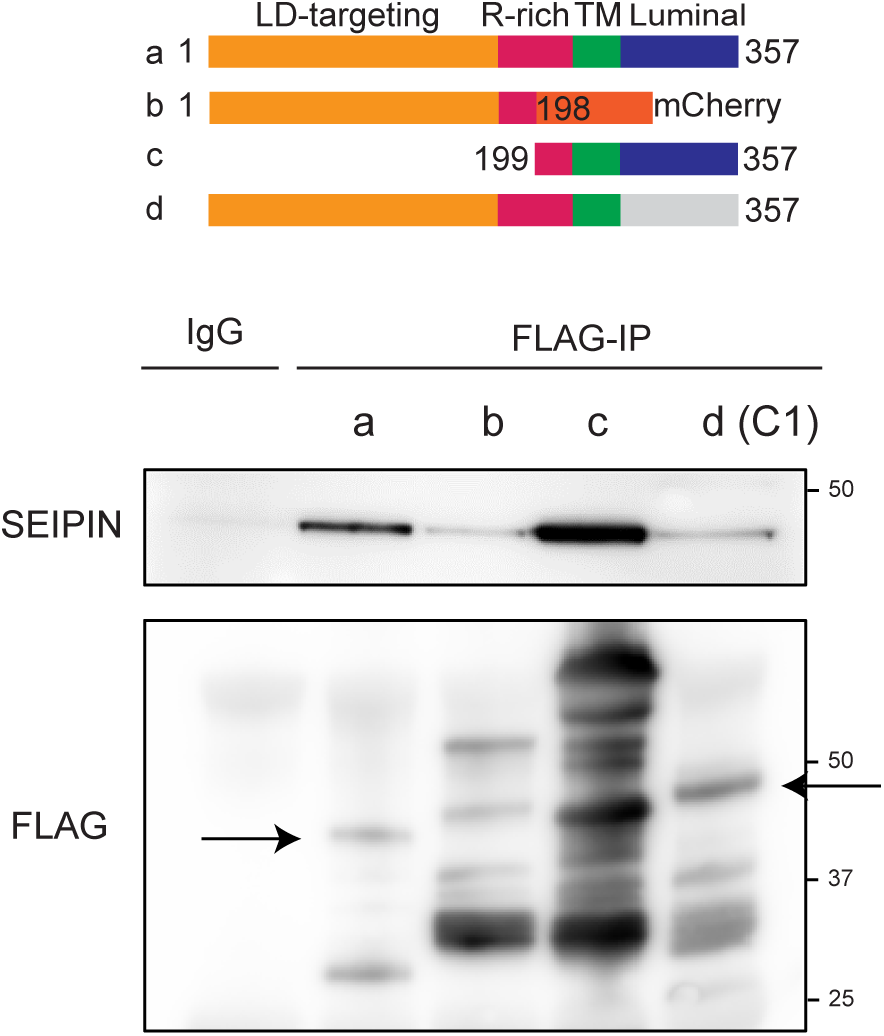
The ER luminal domain of CLSTN3B mediates its association with SEIPIN. Schematic representation of FLAG-tagged CLSTN3B constructs (top) and co-immunoprecipitation analysis of their interaction with SEIPIN (bottom). The constructs include full-length CLSTN3B (a), the N-terminal LD-targeting fragment (residues 1-198) fused to mCherry (b), the C-terminal fragment (residues 199-357) (c), and the CLSTN3B-CLSTN1 hybrid (C1) in which the ER luminal domain of CLSTN3B is replaced by the corresponding region of CLSTN1 (d). FLAG immunoprecipitates were analyzed by immunoblotting for SEIPIN and FLAG, with IgG serving as a negative control. Arrows indicate the positions of full-length CLSTN3B and the C1 hybrid protein.

**Figure S3.**
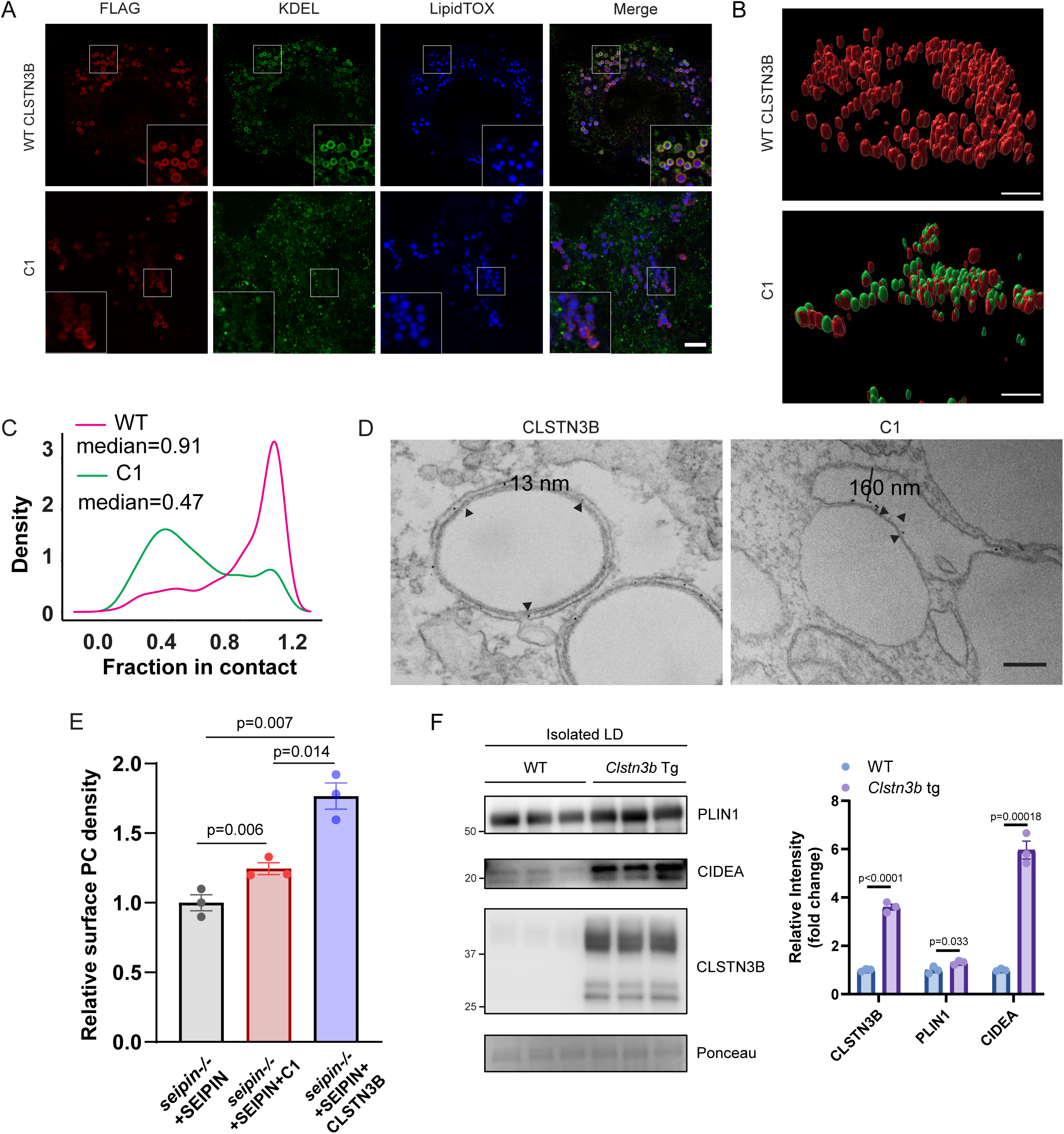
The association of CLSTN3B with SEIPIN promotes extensive ER–LD contacts and phospholipid deposition onto LD surfaces. (A) Representative confocal images of cells expressing FLAG-tagged WT CLSTN3B or the C1 hybrid, stained for FLAG, the ER luminal marker KDEL, and LDs (LipidTOX). Insets show enlarged views of the boxed regions. (B) Representative 3D reconstructions illustrating the extent of WT CLSTN3B or C1 coverage of LD surfaces. (C) Density distributions of the fraction of individual LD surfaces in contact with WT CLSTN3B or C1, with median values indicated. (D) Representative transmission electron microscopy images showing extensive and closely apposed ER-LD contacts in cells expressing WT CLSTN3B, in contrast to the more loosely associated ER membranes in cells expressing C1. Arrowheads indicate ER membranes adjacent to LDs, with representative separation distances indicated. (E) Relative phosphatidylcholine (PC) density on LD surfaces isolated from SEIPIN-deficient cells reconstituted with SEIPIN alone or together with C1 or WT CLSTN3B. PC abundance was normalized to the calculated total LD surface area and expressed relative to cells reconstituted with SEIPIN alone. Individual data points and P values are indicated. Scale bars, 5 μm (A), 2 μm (B), and 200 nm (D). (F), Immunoblot analysis and densitometric quantitation of PLIN1, CIDEA and CLSTN3B in LD fractions isolated from WT and *Clstn3b* Tg BAT. Equal amount of protein was loaded in each lane. Ponceau S staining is shown as a loading control.

**Figure S4.**
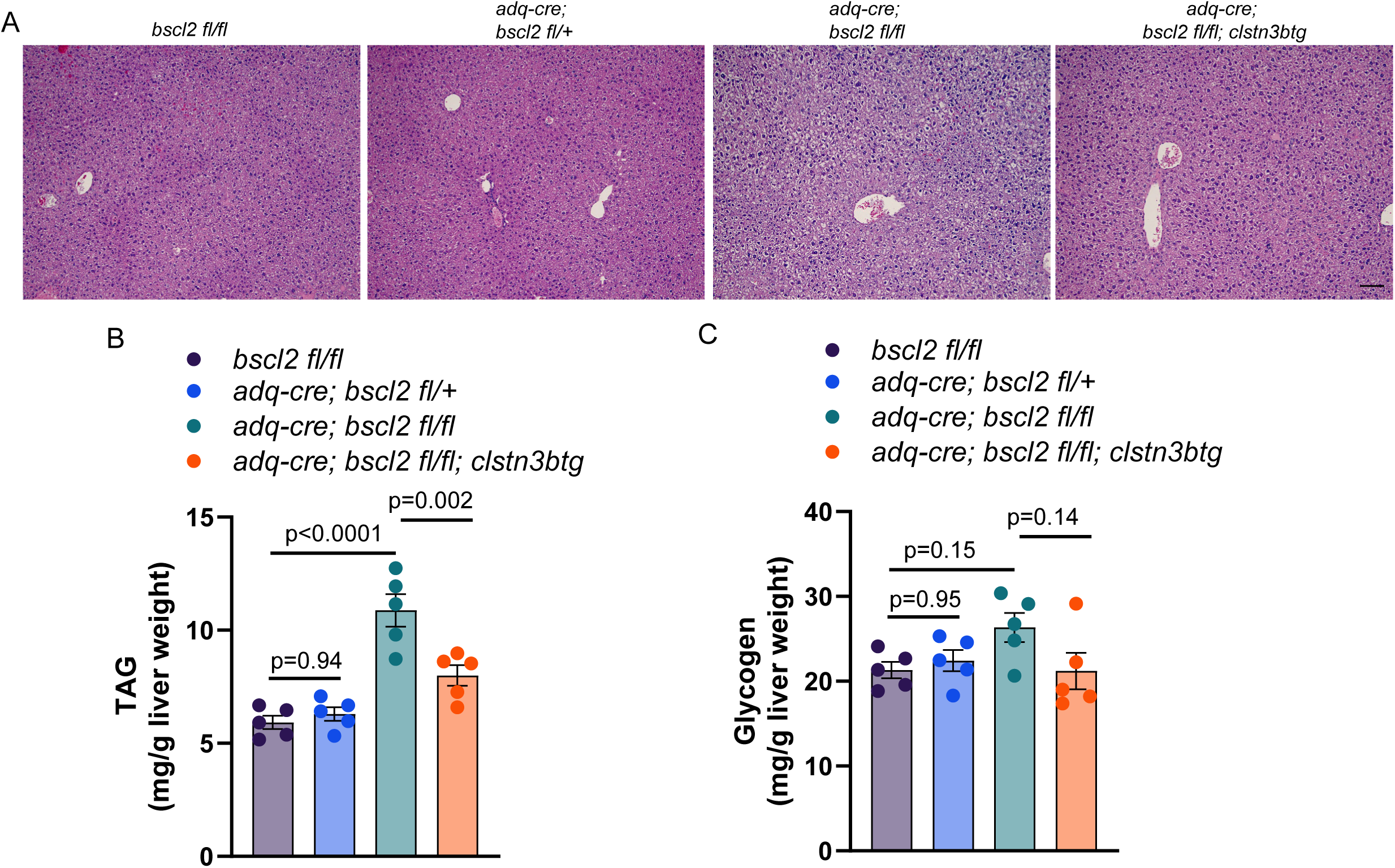
CLSTN3B overexpression attenuates hepatic lipid accumulation in adipocyte-specific SEIPIN-deficient mice. (A) Representative H&E-stained liver sections from mice of the indicated genotypes. Scale bar, 100 µm. (B, C) Hepatic triglyceride (TAG) (B) and glycogen (C) contents normalized to liver weight (n = 5 mice per genotype). Data are presented as mean ± SEM. Each data point represents an individual mouse. Statistical significance was determined by one-way ANOVA followed by Tukey’s multiple comparisons test. P values are indicated.

**Figure S5.**
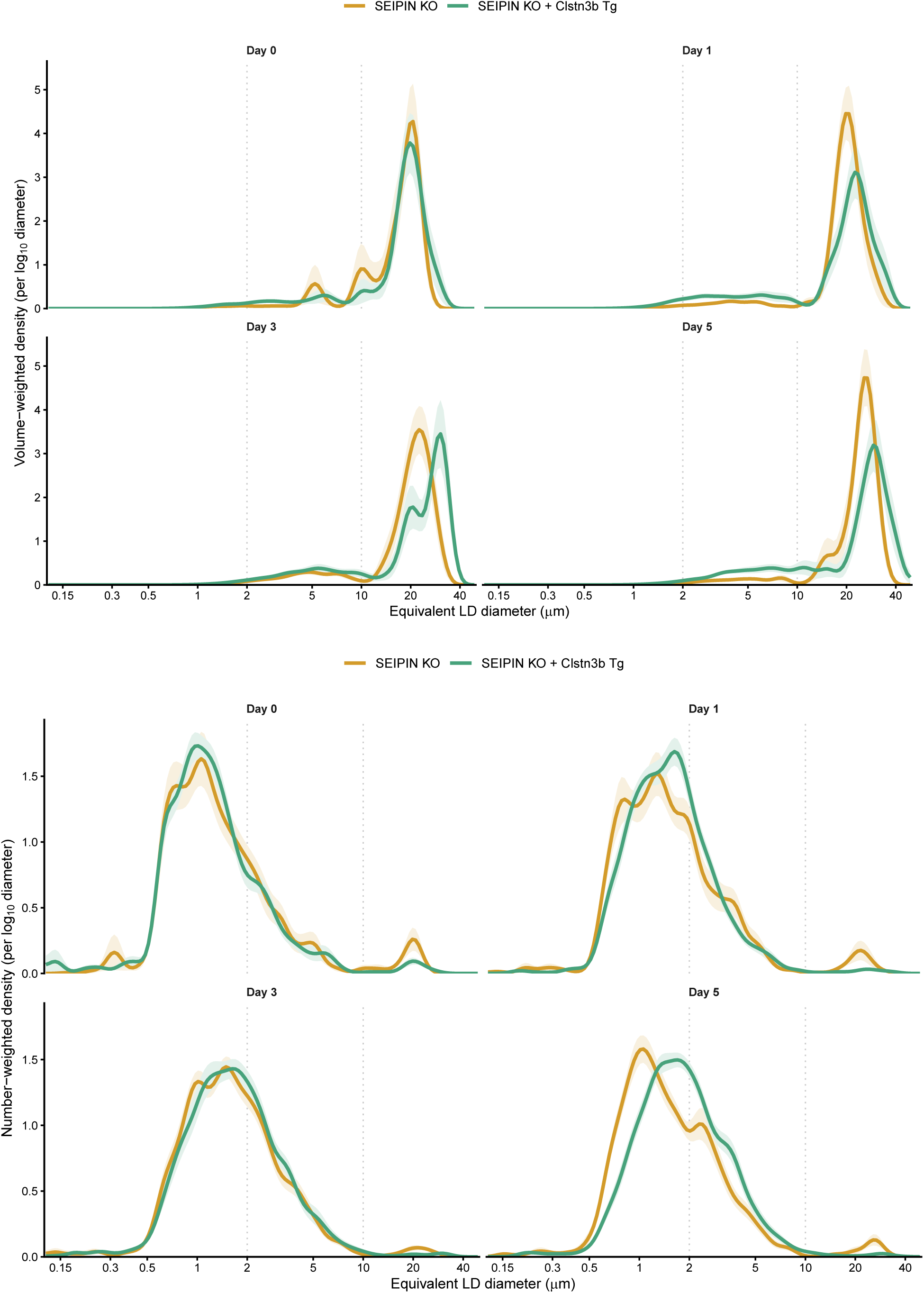
LD size distributions in SEIPIN-deficient brown adipocytes following NE withdrawal. Volume-weighted (top) and number-weighted (bottom) distributions of equivalent LD diameters in primary brown adipocytes from *Bscl2* KO and *Bscl2* KO; *Clstn3b* Tg mice at days 0, 1, 3 and 5 following NE withdrawal. Distributions were normalized within individual adipocytes and subsequently averaged across adipocytes with equal weighting. Solid lines and shaded bands represent mean and s.e.m., respectively. Vertical dotted lines indicate equivalent LD diameters of 2 and 10 µm. Sample sizes at days 0, 1, 3 and 5 were 18, 20, 26 and 22 adipocytes for *Bscl2* KO and 21, 25, 19 and 23 adipocytes for *Bscl2* KO; *Clstn3b* Tg, respectively.

**Figure S6.**
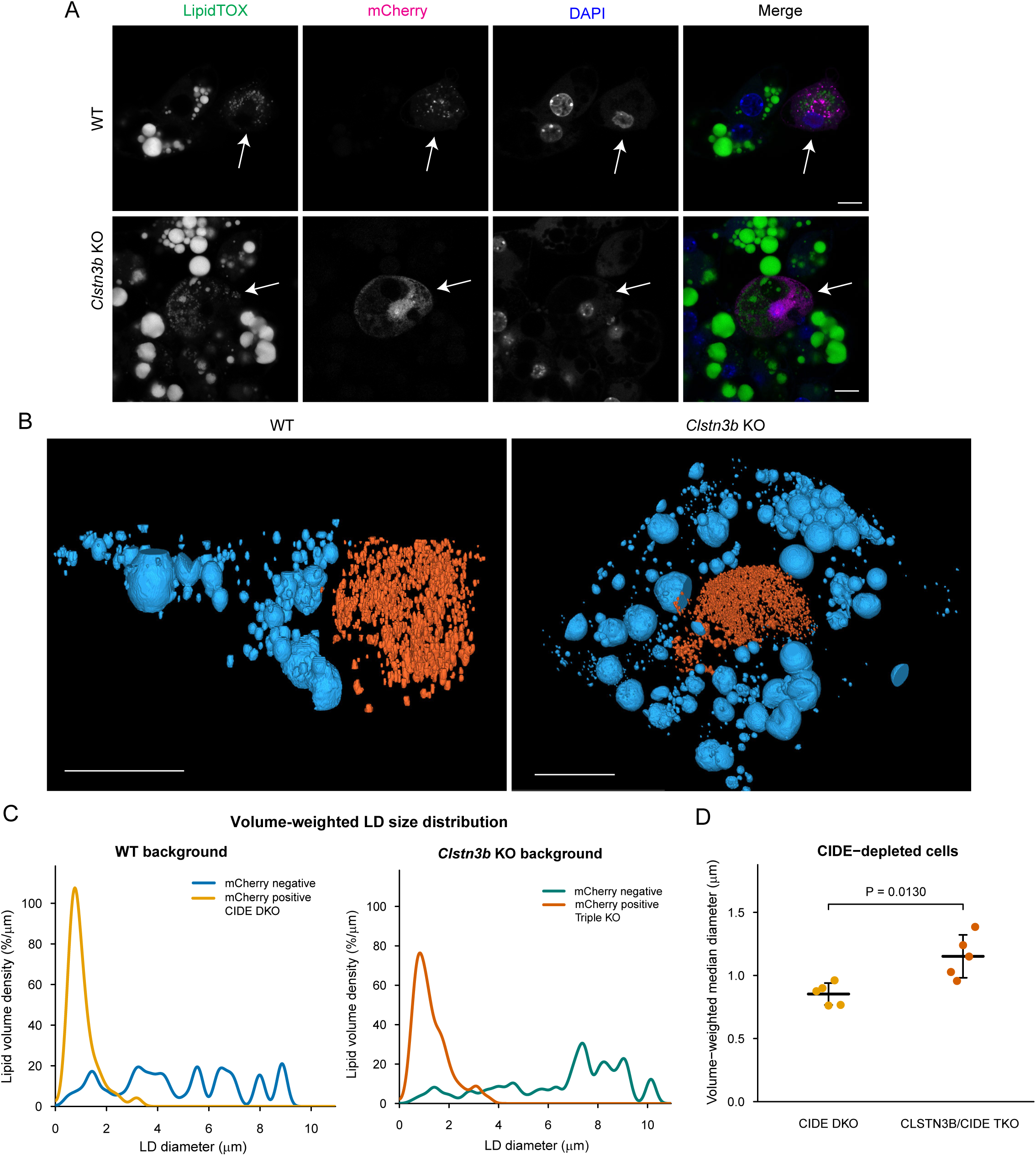
Acute depletion of CIDEA and CIDEC suppresses LD enlargement in both WT and Clstn3b KO brown adipocytes. (A) Representative images of BAT-derived SVF adipocytes transfected with mCherry-marked CRISPR constructs targeting Cidea and Cidec. Arrows indicate mCherry-positive cells. Top, WT background; bottom, *Clstn3b* KO background. (B) Representative 3D reconstructions of LDs from neighboring untransfected cells (blue) and mCherry-positive CIDE-depleted cells (orange) in WT background (left) and *Clstn3b* KO background (right). (C) Pooled volume-weighted LD size distributions from five imaging fields in WT background (left) and Clstn3b KO background (right), comparing mCherry-negative cells with mCherry-positive CIDE-depleted cells. (D) Field-level comparison of the volume-weighted median lipid droplet diameter in CIDE-depleted cells from WT and *Clstn3b* KO backgrounds. Each point represents one imaging field; bars indicate mean ± SD. Welch’s two-sided t-test, P = 0.0130. All scale bars, 10 μm.

**Figure S7.**
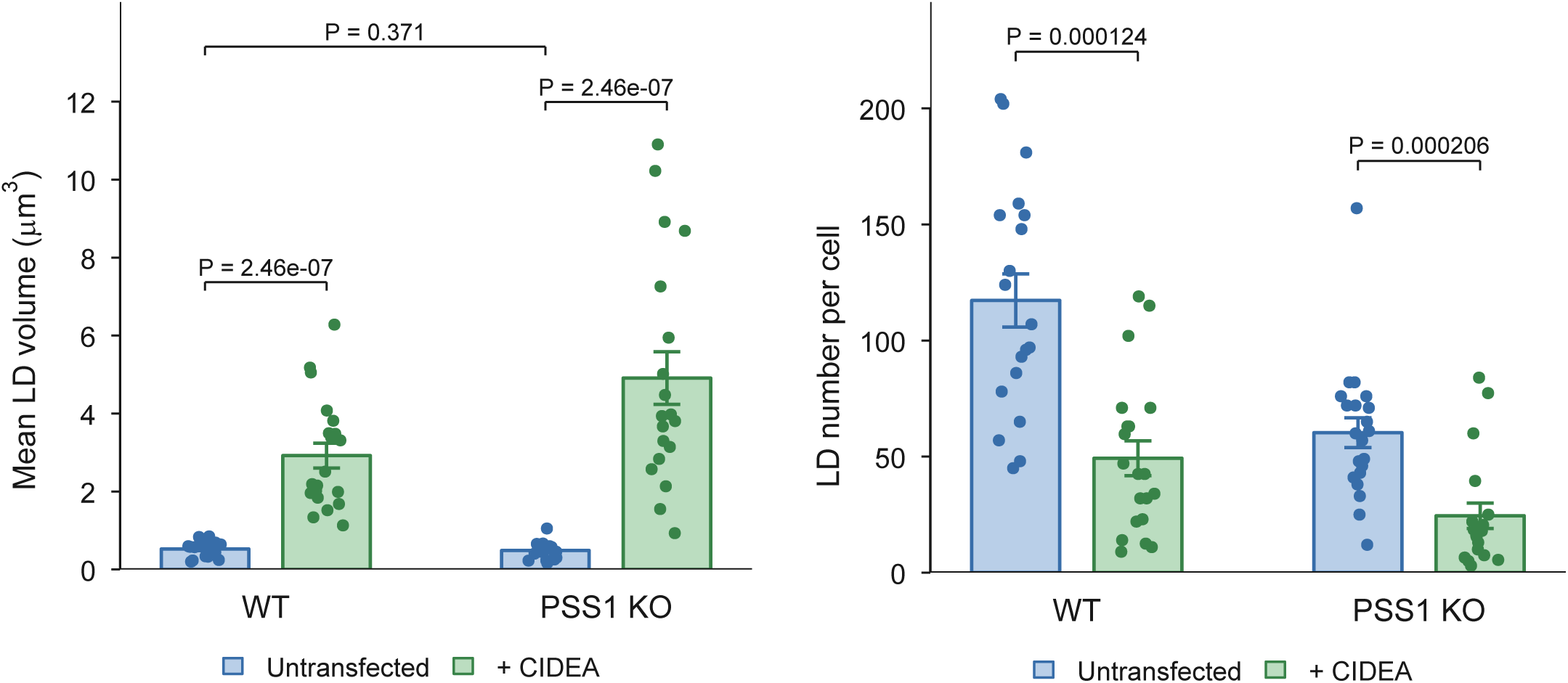
Quantification of LD size and number in CHO cells. Quantification of mean individual LD volume (left) and LD number per cell (right) in untransfected and CIDEA-expressing WT and PTDSS1 KO CHO cells. For imaging fields containing multiple cells, LD number per cell was calculated by dividing the total number of LDs by the number of cells within the selected region. Each dot represents an individual imaging field (n = 19, 20, 21 and 19 fields, corresponding to 19, 33, 21 and 33 cells for WT untransfected, WT CIDEA-expressing, PSS1 KO untransfected and PSS1 KO CIDEA-expressing groups, respectively). Data are presented as mean ± s.e.m. Statistical significance was determined using two-sided unpaired Mann-Whitney U-tests with Holm correction for multiple comparisons, applied separately to each quantification.

## Notes

### Competing Interest Statement

The authors have declared no competing interest.

